# Nonlinear frequency mixing as a mechanism for the generation of infra-slow oscillations in coupled neural mass models

**DOI:** 10.64898/2026.12.02.770783

**Authors:** Alex Just, Borja Mercadal, Giulio Ruffini

## Abstract

Infra-slow oscillations (ISOs, below **0.1** Hz) are a prominent feature of spontaneous brain activity, observed in electrophysiology, behaviour, and resting-state functional MRI. In whole-brain modelling, generating these slow rhythms from networks of fast oscillators presents a persistent generative problem. Existing frameworks rely heavily on network-level mechanisms, including conduction delays, stochastic noise, or proximity to a bifurcation. Here, we present a deterministic, delay-free, and noise-free mechanism for ISO generation. We demonstrate that the static sigmoidal firing-rate function of rate-based neural mass models, which captures the heterogeneous distribution of firing thresholds within neural populations, acts as a continuous-time frequency mixer. When fast carriers from different nodes interact, intermodulation distortion (IMD) generates spectral components at all integer combinations of their frequencies. Provided the operating point lies away from the sigmoid’s inflection point, carriers separated by less than **0.1** Hz yield difference tones directly within the infra-slow band. We derive this spectrum analytically and validate it through the simulated emergence of BOLD signals across alpha-band Jansen–Rit architectures of increasing complexity: a forced column, two coupled columns, and a 74-node whole-brain network. Under this framework, delays, noise, and proximity to a local bifurcation become unnecessary, shifting the generative role directly to the nonlinear properties of the mesoscopic scale. Within this model, ISO generation required that the network maintain spectrally proximate carriers that reach the same sigmoid without fully synchronising, and an operating point away from the sigmoid’s centre of symmetry.

## 1 Introduction

Whole-brain models (WBMs) reproduce resting-state functional connectivity and the dynamics of the blood-oxygen-level-dependent (BOLD) signal by coupling mesoscopic neural mass models (NMMs) through anatomical connectomes and transducing their output into a haemodynamic signal (Deco et al. 2008; Sanz-Leon et al. 2015). Each NMM collapses the spiking dynamics of a cortical region onto its mean membrane potential and mean firing rate (Wilson and Cowan 1972), providing a proxy for the local field potential (LFP). The nodes are coupled through an anatomical structural connectivity (SC) matrix (Hagmann et al. 2008; Gilson et al. 2016), so that the model produces a network of interacting regional LFPs. This output is electrical, whereas functional magnetic resonance imaging (fMRI) measures haemodynamics. To compare the two, each regional signal is passed through the Balloon–Windkessel forward model (Buxton et al. 1998; Friston et al. 2000), which reproduces the waveform and amplitude of the empirical BOLD response (Buxton et al. 1998, 2004). In human cortex, the BOLD signal closely tracks the local neuronal firing rate and the power of high-frequency (gamma-band) LFP activity (Mukamel et al. 2005). The simulated BOLD signals can then be compared with the resting-state networks measured with fMRI (Biswal et al. 1995; Fox and Raichle 2007), a reproducible functional architecture whose organisation tracks cognition, development and disease.

This pipeline poses a generative problem. The Balloon–Windkessel model acts as a nonlinear low-pass filter with a cutoff of the order of 0.1 Hz, so detectable BOLD signals require the neural drive to carry spectral power in or near the infra-slow band (ISB). Throughout this work, the ISB denotes frequencies below 0.1 Hz, the haemodynamic pass-band^1^. Rate-based NMMs, however, are tuned to fast bands: the Jansen–Rit model to the alpha band (Grimbert and Faugeras 2006), pyramidal–interneuron network gamma (PING) models to the gamma band (Börgers and Kopell 2003; Wang 2010), and laminar models to both (Sanchez-Todo et al. 2023; Ruffini et al. 2025). These bands lie two to three orders of magnitude above the cutoff. How, then, does the coupled system generate the infra-slow content that BOLD expresses? Existing models differ in how this content reaches the haemodynamic model. In the first group, infra-slow oscillations (ISOs) are the slow envelope of fast carriers, extracted post hoc, either by rectification before the haemodynamic filter or as band-limited power (BLP). Ghosh et al. (2008) couple FitzHugh–Nagumo nodes on the macaque connectome with conduction delays and noise, placing the network close to an instability, on its stable side, where noise-driven excursions produce fluctuations below 0.1 Hz. Cabral et al. (2014) obtain the envelope from the metastable formation and dissolution of delay-locked synchronised clusters of gamma-band oscillators, later formalised as metastable oscillatory modes (Cabral et al. 2022). In the second group, ISOs are raw spectral power in the neural signal, which enters the haemodynamic model without rectification. Deco et al. (2009) and Cabral et al. (2011) obtain this low-frequency power from the delay-mediated metastable cluster synchronisation of coupled Wilson–Cowan (with noise) and Kuramoto oscillators, respectively. Deco and Jirsa (2012) produce firing-rate content below 0.1 Hz from a spiking network poised near multistable “ghost” attractors, and Deco et al. (2017b) represent each node as a Stuart–Landau oscillator near its Hopf bifurcation, with a natural frequency tuned to the empirical BOLD spectrum.

These mechanisms differ in the object they feed to the haemodynamic model, and each depends on one or more network-level ingredients: conduction delays, stochastic input, or proximity to a bifurcation. Slow components have been reported qualitatively in delay-free, noise-free networks of fast-oscillating (gamma-band PING) populations (Lleal Custey et al. 2022), but an analytical account of the mechanism is still missing.

Here we build upon the observation of Lleal Custey et al. (2022) and present a mechanism for ISO generation in a network of alpha-band oscillators that makes these network-level ingredients not necessary. We structure this proposed mechanism across three levels: mathematical, numerical, and biological. Mathematically, it is an exact statement that any static nonlinearity with even-order terms acts as a continuous-time frequency mixer; through intermodulation distortion (IMD), it generates spectral components at all integer linear combinations of incoming frequencies. Numerically, we demonstrate this using Jansen–Rit models across three scales of increasing complexity: a forced single node, a pair of coupled nodes, and a whole-brain network. We show that when connectivity brings fast carriers from different nodes onto the local static sigmoidal firing-rate function, the sigmoid mixes them. Provided the carriers are close in frequency and the sigmoid operates away from its centre of symmetry, the generated difference tones fall directly within the infra-slow band (ISB). In these simulated deterministic, delay-free, and noise-free networks, this mechanism requires frequency heterogeneity and spectral proximity among the carriers. In this setting, the slow envelope that envelope-based models extract post hoc is already present in the firing rate as raw spectral content; the network-level consequences are examined in Ruffini et al. (2026a). Biologically, because this static sigmoid reflects the heterogeneous firing thresholds across a neuronal population (Wilson and Cowan 1972; Lopes da Silva et al. 1974; Freeman 1975), we propose that the emergence of ISOs is rooted directly in the nonlinear properties of the mesoscopic scale.

## 2 Mathematical framework: intermodulation distortion

The proposed mechanism has a direct precedent in radio-frequency engineering, where IMD is the physical basis for recovering a slow message from a fast carrier. Because the information of interest lies at low (baseband) frequencies, whereas efficient propagation requires high frequencies, a message *m*(*t*) is transmitted by multiplying it onto a fast carrier *c*(*t*) = *A*_*c*_ cos(2*πf*_*c*_*t*), so that *m*(*t*) sets the amplitude envelope of the transmitted signal. This is amplitude modulation (AM).

The envelope, however, has no spectral component of its own. For a single message tone *m*(*t*) = cos(2*πf*_*m*_*t*), all the energy lies at the carrier frequency *f*_*c*_ and at the two sidebands *f*_*c*_ *± f*_*m*_, and none at the message frequency *f*_*m*_. The message therefore cannot be recovered by linear filtering alone. Its recovery requires demodulation, which shifts the sideband energy back to baseband, where a low-pass filter can capture it. IMD is the nonlinear operation that performs this shift.

Consider a signal containing several frequencies,

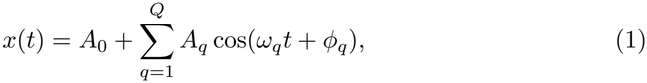

passed through a static nonlinearity *S* that admits a Taylor expansion about its operating point *A*_0_, 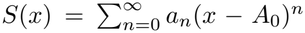. Expanding the powers (*x − A*_0_)^*n*^ multiplies the individual frequency components with one another, and repeated application of the trigonometric product-to-sum identities shows that the output contains all integer linear combinations of the input frequencies. These combinations form the intermodulation lattice

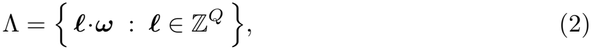

where ω = (*ω*_1_, …, *ω*_*Q*_) is the vector of carrier frequencies, *l ∈* ℤ^*Q*^ is the integer index of a spectral line, and *l ·* ω = ∑_*q*_ *l*_*q*_ *ω*_*q*_ is the corresponding combination frequency (Section A.5). The amplitude of a lattice line is bounded by a quantity that decreases geometrically with its total multiplicity *n*_min_(*l*) = ∑_*q*_ |*l*_*q*_|, the minimum number of carrier factors needed to form it (Equation (A.36)). Low-multiplicity lines, such as the pairwise difference tones (*n*_min_ = 2), are therefore typically much stronger than high-multiplicity combinations (Sections A.7 and A.8; the complete derivation is given in Appendix A).

Passing an AM signal through a nonlinear element, such as a diode or, in our context, a neural sigmoidal transfer function, makes the carrier *f*_*c*_ and the sidebands *f*_*c*_ *± f*_*m*_ intermodulate. Among the resulting products is the difference between the carrier and the lower sideband, *f*_*c*_ *−* (*f*_*c*_ *− f*_*m*_) = *f*_*m*_, which is exactly the frequency of the message encoded in the envelope. The message can then be recovered with a low-pass filter.

Applied to the input in Equation (1), the lattice in Equation (2) predicts that the lowest-order components that can enter the ISB are the pairwise difference tones 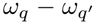, which fall in the ISB when the carriers are sufficiently close. Higher-order combinations can be slower but are weaker. These difference tones are precisely the frequencies at which the amplitude of the multi-carrier signal fluctuates, that is, the frequencies of its squared envelope, the band-limited power (BLP), which standard analysis pipelines obtain post hoc by rectification (de Pasquale et al. 2010; Brookes et al. 2011; Hipp et al. 2012). In this sense, the population sigmoid acts as a demodulator: the slow message carried by the envelope of the fast rhythms, which BLP analyses recover a posteriori, is produced directly by the nonlinearity as genuine spectral energy in its output. To leading (second) order, the difference-frequency content of the sigmoid output is proportional to the BLP of its input, so that both quantities describe the same slow signal.

IMD is thus a generic nonlinear frequency-mixing mechanism (Pedro and Carvalho 2003) that generates new spectral components from existing carriers, among them the difference-frequency components that carry the fluctuations of the BLP. Figure 1 illustrates this mechanism for two close carriers, and Section A.9 validates the spectral expansion numerically.

**Fig. 1.**
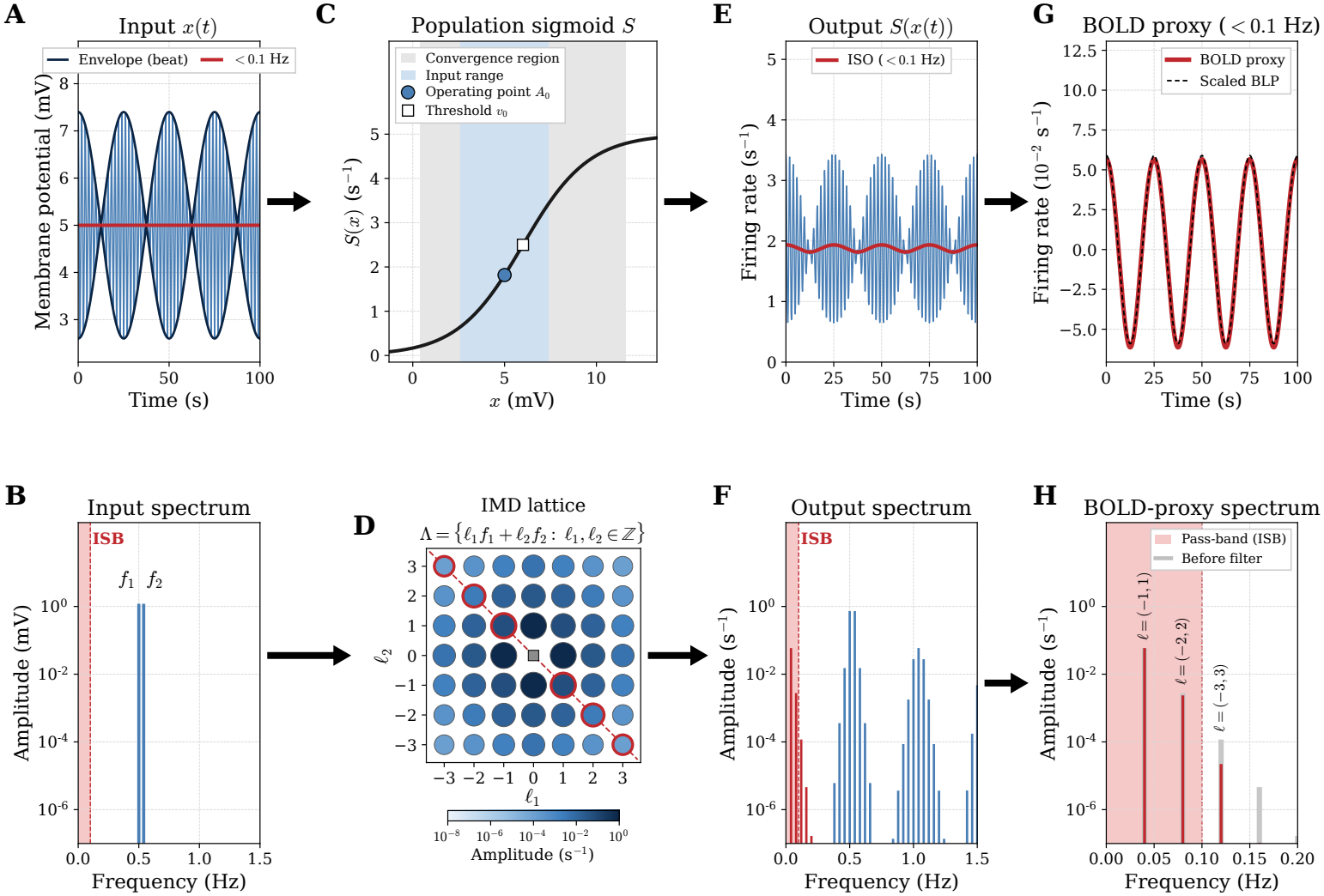
The population sigmoid as an infra-slow demodulator. The input *x*(*t*) (Equation (1)) consists of two carriers of equal amplitude (*A*_1_ = *A*_2_ = 1.2 mV) at *f*_1_ = *ω*_1_*/*2*π* = 0.50 Hz and *f*_2_ = 0.54 Hz (lowered from alpha-band values for visibility; the baseband depends only on the detuning *f*_2_ *− f*_1_) around the operating point *A*_0_ = 5 mV, and is passed through the Jansen–Rit sigmoid *S* (Table B.1). Top row: time domain; bottom row: frequency domain; arrows indicate the signal flow. (A) The carriers beat: the envelope (dark line) oscillates at *f*_2_ *− f*_1_, but the content of *x*(*t*) below 0.1 Hz (red) is constant. (B) Input spectrum: all energy lies at the two carriers, and the ISB is empty. (C) Sigmoid with the operating point *A*_0_, the threshold *v*_0_, the range swept by the input and the region in which its series expansion converges (Equation (A.10)). (D) Action of the sigmoid in the frequency domain: each circle is a line *l* = (*l*_1_, *l*_2_) of the intermodulation lattice Λ (Equation (2), written here in hertz), located at frequency |*l*_1_*f*_1_ + *l*_2_*f*_2_ |; its colour (logarithmic scale, bottom) gives its amplitude 2|*B*_***l***_| (Equation (A.11)), and the grey square is the mean level (*l* = **0**). The circles outlined in red, on the anti-diagonal *l*_1_ = *− l*_2_, form the difference family. Amplitudes decrease away from the origin, that is, with increasing total multiplicity *n*_min_(*l*) = |*l*_1_| + |*l*_2_|. (E) Output firing rate *S*(*x*(*t*)), whose content below 0.1 Hz (red) now oscillates at the beat frequency: an ISO. (F) Output spectrum: contains all the integer combinations of the input frequencies, and the difference family (red) populates the ISB. (G) BOLD proxy, obtained by applying a low-pass filter at 0.1 Hz to the output as an approximation of the haemodynamic filter; to leading order it is proportional to the squared envelope of the input (the BLP, dashed). Higher-order difference tones also pass the filter, such as the *l* = (*−*2, 2) line at 0.08 Hz, which is absent from the BLP. (H) Spectrum of the BOLD proxy: only the difference tones at multiples of *f*_2_ *− f*_1_ remain, labelled by their lattice index *l*.

## 3 Methods

### 3.1 Computational models

#### Jansen–Rit model

Throughout this study, we use the Jansen–Rit (JR) NMM (Jansen and Rit 1995). It represents a cortical column as three interacting populations: pyramidal neurons and excitatory and inhibitory interneurons. Each population applies two operations in turn. A linear, time-invariant synaptic kernel convolves the incoming mean firing rate with a second-order (alpha-function) impulse response, producing a mean postsynaptic potential. A static sigmoid then maps a mean membrane potential onto a mean firing rate,

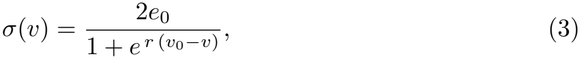

where 2*e*_0_ is the maximal firing rate, *v*_0_ the firing threshold and *r* the steepness parameter; the slope at the inflection point is *e*_0_*r/*2 (equal to 0.70 s^−1^mV^−1^ for the standard parameters). The sigmoid is the only nonlinearity of the model. The dynamics of a column are governed by the six-dimensional system

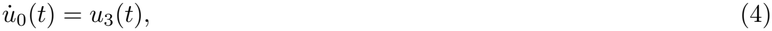

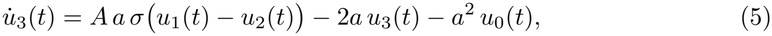

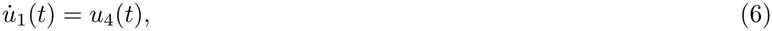

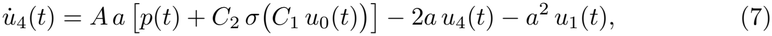

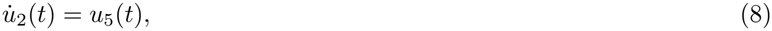

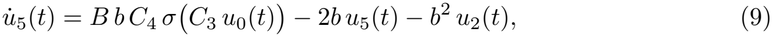

where *u*_0_ is the postsynaptic potential produced by the output of the pyramidal population, *u*_1_ and *u*_2_ are the excitatory and inhibitory postsynaptic potentials received by the pyramidal population, *u*_3_–*u*_5_ are their time derivatives, *C*_1_, …, *C*_4_ are the intrinsic connectivity constants and *p*(*t*) is the external input to the pyramidal population. The output of the column is the net pyramidal membrane potential *v*(*t*) = *u*_1_(*t*) *− u*_2_(*t*), or the corresponding firing rate *σ*(*v*(*t*)). Parameter values are listed in Table B.1.

The constant input *p* directly tunes the intrinsic frequency of the column. Over the input ranges used in this study (*p ∈* [200, 300] s^−1^ in the single- and two-column analyses, extended to [190, 310] s^−1^ in the whole-brain model), each column sits on a stable limit cycle inside the oscillatory regime 90 *< p <* 315 s^−1^ (Grimbert and Faugeras 2006). Its frequency *f*_JR_ increases monotonically with *p*, rising from 10.86 to 11.14 Hz over *p ∈* [200, 300] s^−1^ (Figure B.1).

#### Balloon–Windkessel model

To translate the simulated mesoscopic neural activity into a synthetic BOLD signal, the output of each JR column is passed through the Balloon–Windkessel haemodynamic model (Friston et al. 2000). The neural drive to the haemodynamic model is the total excitatory synaptic activity of the column, normalised to its temporal mean *X*_0_,

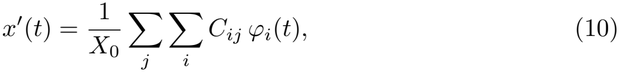

where *φ*_*i*_(*t*) is the firing rate of the presynaptic population *i, C*_*ij*_ is the intrinsic connectivity constant from population *i* to population *j*, and the normalisation term, *X*_0_, is the temporal mean of the drive (discarding its first 5 s), so that the state variables of the model are defined relative to rest. The sum runs over excitatory synapses only, which follows the evidence that excitatory glutamatergic synapses are the dominant trigger of astrocyte-mediated vasodilation (Figley and Stroman 2011).

The haemodynamic response lags the neural drive by approximately 5 s and acts as a nonlinear low-pass filter with an effective cutoff near 0.1 Hz. Although the Balloon–Windkessel model is itself nonlinear, its input stage acts as a strong linear low-pass filter that heavily attenuates the fast carriers before they reach the haemodynamic nonlinearities, meaning it cannot perform the demodulation itself. The equations and parameter values are given in Appendix D.

#### Whole-brain model

Whole-brain models were built using the default 76-region structural connectivity matrix of The Virtual Brain (TVB) platform (Sanz Leon et al. 2013) (Figure C.1). This matrix uses the Regional Map parcellation (Kötter and Wanke 2005), with directed connection weights derived from macaque tract-tracing data collated in the CoCoMac database (Bakker et al. 2012; Bezgin et al. 2012) and mapped onto the human cortex. Since conduction delays were not considered in the model, the tract lengths provided with the matrix were not used. Self-connections were removed, and the two regions that have no connections in this matrix (the left and right corpus callosum) were excluded. The remaining 74-node matrix was row-sum normalised to equalise the total input weight received by each node, and multiplied by a global coupling parameter *G* that uniformly scales all inter-node connection strengths. Nodes interact through their pyramidal firing rates: the firing rate *σ*(*v*_*j*_) of node *j* reaches the pyramidal population of node *i* through an excitatory synapse with the same kinetics (*A, a*) as the external input, weighted by *G w*_*ij*_ and without delay.

To induce the frequency heterogeneity required by the intermodulation mechanism, we exploited the dependence of the JR limit-cycle frequency on its input (Figure B.1). Each node *i* receives a constant, deterministic input *p*_*i*_ drawn from a uniform distribution on 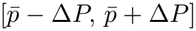, where the input spread Δ*P* is the half-width of the distribution (the total spread of inputs is 2Δ*P*) and controls the spread of operating points across the network and therefore the heterogeneity of the intrinsic frequencies. The mean input 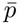 and the spread Δ*P* were bounded so that every node remains within the oscillatory range 90 *< p <* 315 s^−1^ and none enters the fixed-point regime (Grimbert and Faugeras 2006).

### 3.2 Network metrics

The dynamics of the whole-brain model are characterised by two complementary observables: the phase coherence of alpha-band activity across the network and the spectral complexity of the local firing-rate signals.

#### Phase synchronisation

The firing rate of each node is band-pass filtered in the alpha band (6–14 Hz) with a zero-phase, fourth-order Butterworth filter, and the instantaneous phase *ϕ*_*j*_(*t*) is extracted from the Hilbert transform of the filtered signal. To remove boundary artefacts of the Hilbert transform, 2 s are discarded at each end of the phase series. The instantaneous global synchronisation is quantified by the Kuramoto order parameter

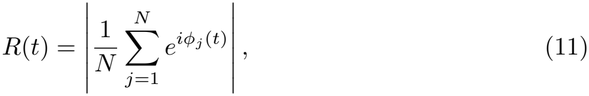

where *N* is the number of nodes. The mean synchronisation is defined as the temporal average ⟨*R*⟩_*t*_, and the network metastability as the temporal standard deviation *σ*_*R*_ of *R*(*t*).

In the single-node and two-node analyses, the small number of oscillators makes *R*(*t*) a poor estimator, and phase coherence is instead quantified by the phase-locking value (PLV) between pairs of signals,

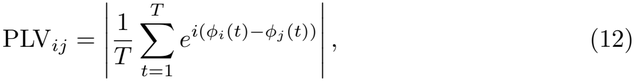

where *T* is the number of samples.

#### Spectral complexity

The dispersion of carrier frequencies and the spectral richness induced by network interactions are quantified by the normalised Shannon spectral entropy (SE). For each node, the power spectral density (PSD) is estimated with Welch’s method and a Hann window, and is normalised into a probability mass function *p*_*k*_ over the *K* frequency bins of the alpha band (6–14 Hz; segment length, smoothing and bin width in Appendix E). The spectral entropy of node *j* is

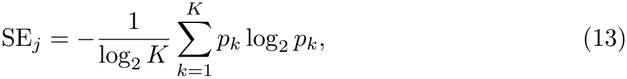

which is bounded between zero, for a spectrum concentrated in a single bin, and one, for a uniform distribution across the band. The spectral entropy is computed for each node rather than for a spatially averaged signal, and the global spectral complexity of the network is defined as the spatial average

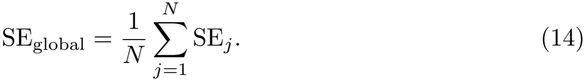

#### BOLD power

The amplitude of the simulated haemodynamic response is quantified by its BOLD power, defined as the temporal variance of the BOLD signal after the initial transient has been discarded,

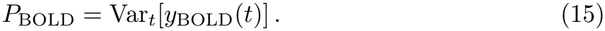

This is a total-power measure, not a band-limited one. In the bidirectionally coupled columns and the whole-brain network, *P*_BOLD_ is the temporal variance of each regional BOLD signal averaged across the columns or nodes (the mean regional BOLD power), ⟨Var_*t*_[*y*_BOLD,*j*_(*t*)] ⟩_*j*_; in the unidirectional two-column case it is the variance of the driven (receiver) column.

### 3.3 Numerical integration

Unless stated otherwise, all simulations use a fourth-order Runge–Kutta integrator with a fixed step of 1*/f*_*s*_ at *f*_*s*_ = 256 Hz; this is also the rate at which the signals are stored, so the integration and sampling rates coincide and no decimation is applied. Simulations start from zero initial conditions, the initial transient is discarded from all analyses, and every infra-slow and BOLD quantity is computed from at least 500 s of analysed signal. This covers at least five periods of a 0.01 Hz component. The per-figure run lengths, discarded transients, parameter grids, inputs, random seed (used only to draw the whole-brain inputs) and spectral settings are collected in Appendix E (Table E.1), which also reports an integration step-size check for two coupled columns at the small detunings on which the slow dynamics depend (Table E.2). Results agree to within 1% across rates except next to the locking boundary, where the BOLD power at 256 Hz is 12.5% below the converged value; the whole-brain model was not included in this check.

## 4 Results

### 4.1 Frequency mixing in the Jansen–Rit model

A single JR column (Figure 2A) behaves as a nonlinear frequency mixer. The sigmoid acts on every spectral component present in the closed-loop signal, including the external forcing and the perturbed limit-cycle frequency, and produces output components at all their integer linear combinations, so that the steady-state spectrum is confined to a discrete intermodulation lattice.

**Fig. 2.**
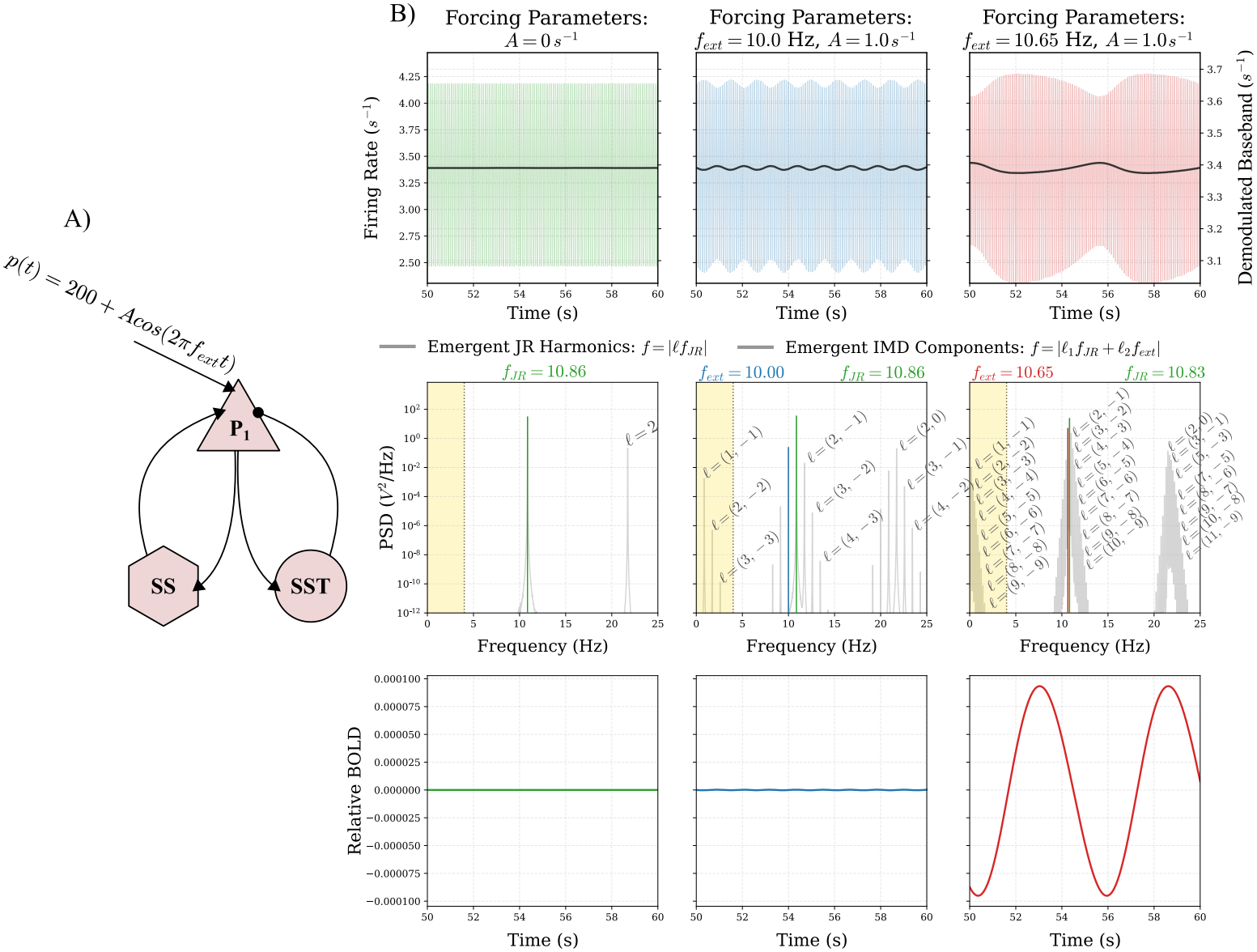
Nonlinear frequency mixing and the emergence of infra-slow BOLD signals in the Jansen–Rit model. (A) Schematic of the closed-loop Jansen–Rit (JR) column. (B) Steady-state neural time series (top), power spectra (middle) and simulated BOLD responses (bottom) under three forcing conditions. Under constant input (left), the spectrum contains only the autonomous limit cycle (*f*_JR_ = 10.86 Hz) and its integer harmonics; without spectral content below 0.1 Hz, the BOLD response remains flat. A weak periodic drive (centre, *f*_ext_ = 10.00 Hz, *A*_ext_ = 1 s^*−*1^) populates the two-dimensional intermodulation lattice *f* = |*l*_1_*f*_ext_ + *l*_2_*f*_JR_|. The difference-frequency components encode the beat between the two carriers and form the demodulated baseband (yellow shaded region), but the detuning is too large, that is, the beat is too fast, to pass the haemodynamic filter, and the BOLD signal remains flat. When the drive approaches the intrinsic frequency (right, *f*_ext_ = 10.65 Hz), the fundamental difference frequency (*≈* 0.18 Hz) approaches the infra-slow band (*<* 0.1 Hz). Because the haemodynamic filter has no sharp cutoff, a BOLD response already emerges; it would be greater if the carriers were closer and the difference frequency fell within the ISB. The BOLD signal is thus a haemodynamic readout of the demodulated beat, carried by the difference-frequency family of intermodulation products.

Under constant input (*p* = 200 s^−1^, no forcing; Figure 2B, left column), the only frequency present is that of the autonomous limit cycle, *f*_JR_ *≈* 10.86 Hz, which arises through the supercritical Hopf bifurcation of the model (Grimbert and Faugeras 2006). Through its Taylor expansion, the sigmoid generates the integer harmonics of this base tone, and the steady-state spectrum is confined to the one-dimensional harmonic lattice, that is, the lattice of Equation (2) with a single carrier *ω*_1_ = 2*πf*_JR_ (Appendix A). Apart from the constant (*l* = 0) component, the output has no spectral support below *f*_JR_. The Balloon–Windkessel model consequently produces no BOLD fluctuations.

Adding a deterministic sinusoidal component *A*_ext_ cos(2*πf*_ext_*t*) to the input *p* introduces a second base tone at *ω*_ext_ = 2*πf*_ext_ (Figure 2B, middle and right columns). Because the sigmoid acts on both tones simultaneously, the steady-state spectrum populates the intermodulation lattice of Equation (2) with two carriers, *ω*_ext_ and *ω*_JR_ (Appendix A). Here *ω*_JR_ now denotes the perturbed limit-cycle frequency, which accounts for any frequency pulling or phase locking induced by the drive.

When the two fast rhythms are close in frequency, the only components of the lattice of Equation (2) that can reach the ISB are the difference-frequency products, (*l*_1_, *l*_2_) = (*l, −l*) with *l* ≠ 0. Every other combination retains a multiple of the fast carrier frequency and therefore remains in the fast bands^2^. The difference-frequency components lie at |*l* Δ*f*|, integer multiples of the detuning Δ*f* = *f*_ext_ *− f*_JR_ between the two carriers. This detuning is the rate at which the carriers drift in and out of phase and, thus, the fundamental frequency of their beat. The generated infra-slow content is therefore the demodulated beat (see Figure 2B, top row), and the absolute detuning |Δ*f*| determines whether these components fall within the ISB and, consequently, whether BOLD fluctuations emerge.

With *A*_ext_ = 1 s^−1^ and *f*_ext_ = 10.00 Hz (Figure 2B, middle column), the spectrum shows the expected two-dimensional lattice, but the detuning |Δ*f*| *≈* 0.86 Hz places the difference-frequency products above the haemodynamic pass-band, and the BOLD signal remains flat. When the drive is moved closer to the limit-cycle frequency (*A*_ext_ = 1 s^−1^, *f*_ext_ = 10.65 Hz), the fundamental difference frequency, that is, the beat frequency (*≈* 0.18 Hz), lies just above the ISB (0.1 Hz). Because the haemodynamic filter has no sharp cutoff, this component is only partially attenuated, and the haemodynamic model produces a measurable BOLD response (Figure 2B, right column). We kept the beat at 0.18 Hz (period *≈* 5.6 s) so that about two beat cycles fit in the 10 s window displayed; a smaller detuning would place the difference frequency fully within the ISB, expressing BOLD with a higher amplitude.

A continuous sweep of *f*_ext_ at a fixed weak amplitude (*A*_ext_ = 1 s^−1^; Figure 3A) shows that the intermodulation lattice is populated for all driving frequencies, so that nonlinear mixing is a generic feature of the forced system. However, BOLD power is largest for |Δ*f*| *<* 0.1 Hz and decays as the difference frequency rises above the ISB (Figure 3B).

**Fig. 3.**
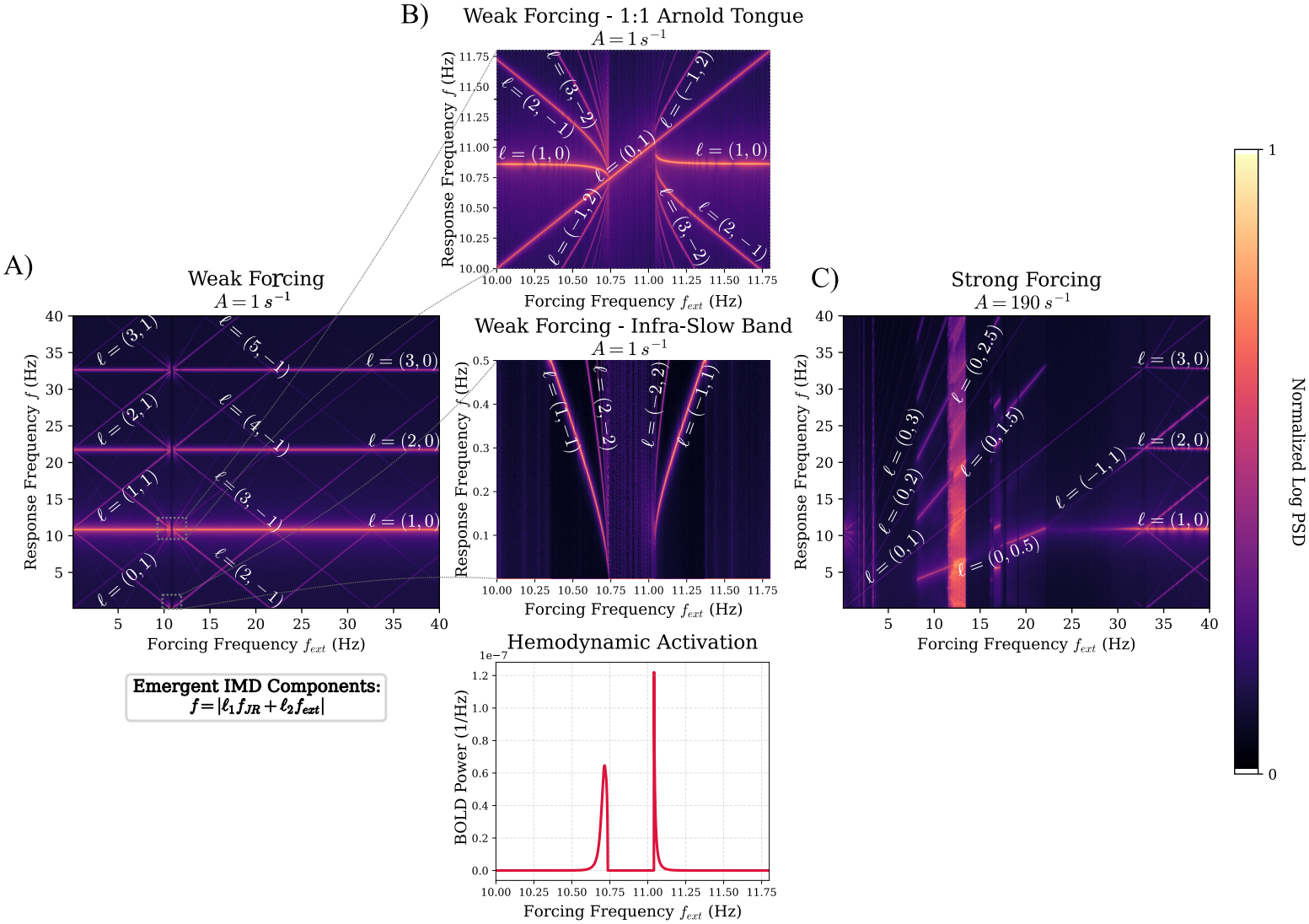
Global spectral structure, phase locking and subharmonic generation in the forced Jansen–Rit model. (A) Power spectral density (PSD) as a function of the driving frequency *f*_ext_ under weak forcing (*A*_ext_ = 1 s^*−*1^). The intermodulation lattice tracks the integer linear combinations of the two base tones. (B) Magnified view of the principal Arnold tongue. As the detuning approaches zero, the two-dimensional lattice collapses onto a one-dimensional harmonic series, which removes the infra-slow beat and the BOLD signal. (C) Steady-state spectral structure under strong forcing (*A*_ext_ = 190 s^*−*1^). The spectrum contains subharmonic components at half-integer multiples of the carriers (e.g. *l* = (0, 0.5) and (0, 1.5)), which lie outside the integer lattice predicted by the intermodulation expansion in the weak-forcing limit.

As the drive approaches the intrinsic rhythm, frequency pulling progressively draws the perturbed limit cycle towards *ω*_ext_. If the detuning becomes too small, the system phase-locks to the drive and enters the principal 1:1 Arnold tongue (Pikovsky et al. 2001). Inside this region, the two-dimensional lattice collapses onto the one-dimensional harmonic set Λ_1:1_ = {*l ω*_ext_ : *l ∈* ℕ}, the difference-frequency products vanish, and the BOLD signal is silenced. BOLD expression is therefore confined to narrow margins at the external border of the Arnold tongue, where the two carriers remain spectrally distinct but close enough to produce an infra-slow beat.

Finally, under strong forcing (*A*_ext_ = 190 s^−1^; Figure 3C), the steady-state spectrum becomes considerably richer. In addition to the integer combination lattice, it contains subharmonic components at half-integer multiples of the carrier frequencies, which lie outside the lattice predicted by the IMD expansion. This marks a breakdown of the weak-forcing two-carrier response. A plausible origin is a change in the dynamics of the loop, namely a period-doubling bifurcation of the forced limit cycle, which creates components at half the oscillation frequency and its odd multiples. We did not characterise this transition, and it lies outside the scope of the present analysis. At high external frequencies, however, the spectrum is again confined to the integer lattice (for *A*_ext_ = 190 s^−1^, this occurs at approximately *f*_ext_ *≈* 31 Hz). This is consistent with the forcing reaching the loop through the excitatory synaptic kernel, which is essentially a second-order low-pass filter (the input *p*(*t*) enters through Equation (7)), so that its effect on the membrane potential decreases with frequency. At sufficiently large *f*_ext_, the effective drive would then be attenuated and the system would return to the weak-forcing regime; we did not test this explanation directly.

### 4.2 Frequency mixing in two coupled neural mass models

We next replace the external sinusoidal drive with the output of a neighbouring column. The local oscillation frequencies are tuned through the constant input of each column, exploiting the dependence of the JR limit-cycle frequency on its input (Figure B.1): we set the inputs of the two columns to 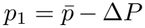 and 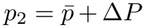, with 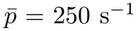, so that the input spread Δ*P* is the half-width of the input range and the two inputs differ by 2Δ*P* . In the unidirectional configuration, column 1 is the sender and column 2 the receiver. Since in the JR model the frequency increases monotonically with the input, Δ*P* sets the nominal detuning between the two intrinsic frequencies.

#### Unidirectionally coupled columns

In a unidirectional (sender–receiver) configuration, replacing the sinusoidal forcing with the output of another column yields results analogous to those of the forced column. The sigmoid of the receiver confines its spectrum to the lattice of Equation (2), whose carriers are now the frequencies of the two columns. Therefore, again, the receiving column expresses a measurable infra-slow BOLD response only when the two intrinsic frequencies are different yet sufficiently close (Figure 4A-C).

**Fig. 4.**
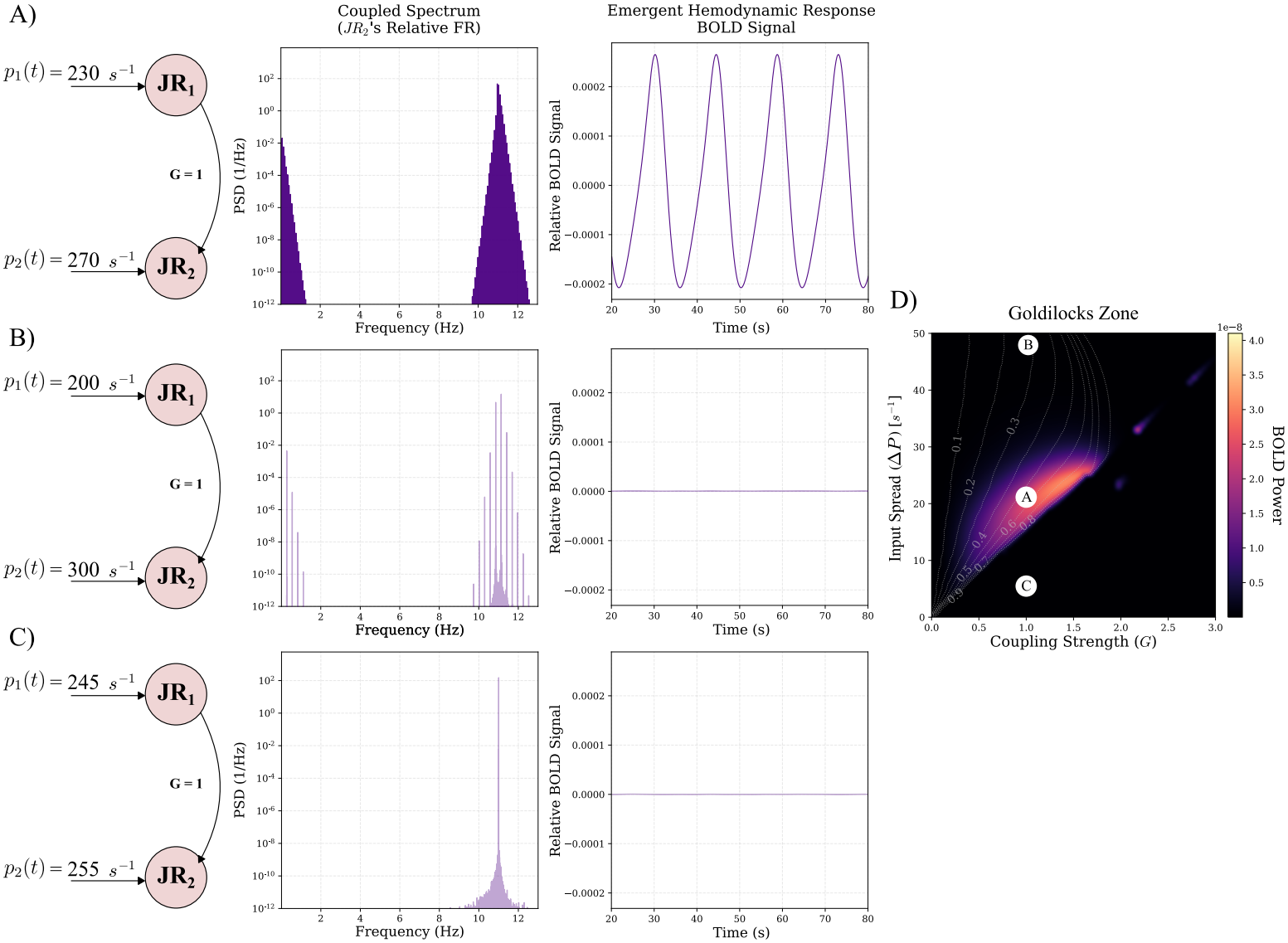
Emergence of infra-slow BOLD signals through intermodulation in unidirectionally coupled Jansen–Rit columns. (A) “Goldilocks” regime (*p*_1_ = 230 s^*−*1^, *p*_2_ = 270 s^*−*1^, *G* = 1). The receiving column is driven by the sending column. The two intrinsic frequencies are close but not locked, so the difference-frequency products (the demodulated beat) fall in the infra-slow band (ISB) and a BOLD response emerges. (B) Large detuning (*p*_1_ = 200 s^*−*1^, *p*_2_ = 300 s^*−*1^, *G* = 1). The columns are tuned to well-separated frequencies; nonlinear mixing still generates an intermodulation lattice, but the fundamental difference frequency is too high to enter the ISB, and the BOLD response remains flat. (C) Entrained regime (*p*_1_ = 245 s^*−*1^, *p*_2_ = 255 s^*−*1^, *G* = 1). The intrinsic frequencies are too close for the given coupling strength, and the receiver phase-locks to the sender. The two-dimensional lattice collapses onto a one-dimensional harmonic series, which removes the infra-slow beat and the BOLD signal. (D) BOLD power as a function of the coupling strength *G* and the input spread Δ*P* . BOLD expression is confined to a wedge-shaped “Goldilocks” zone, bounded on one side by large detunings, whose difference frequencies exceed the haemodynamic cutoff, and on the other by the 1:1 Arnold tongue. The phase-locking value (PLV) contour lines show that the BOLD signal vanishes where PLV = 1.

A sweep of the coupling strength *G* against the input spread Δ*P* shows that BOLD expression in the receiver is confined to a bounded region of the (*G*, Δ*P*) plane, the “Goldilocks” zone (Figure 4D): the region in which the carriers are distinct and their difference frequency lies below the haemodynamic cutoff.

#### Bidirectionally coupled columns

We next consider the fully coupled case, in which the two columns exchange activity symmetrically (Figure 5A). The phenomenology is preserved: the sigmoid of each column acts within its closed loop and generates ISOs, and thus BOLD, in a bounded region of the (*G*, Δ*P*) plane.

**Fig. 5.**
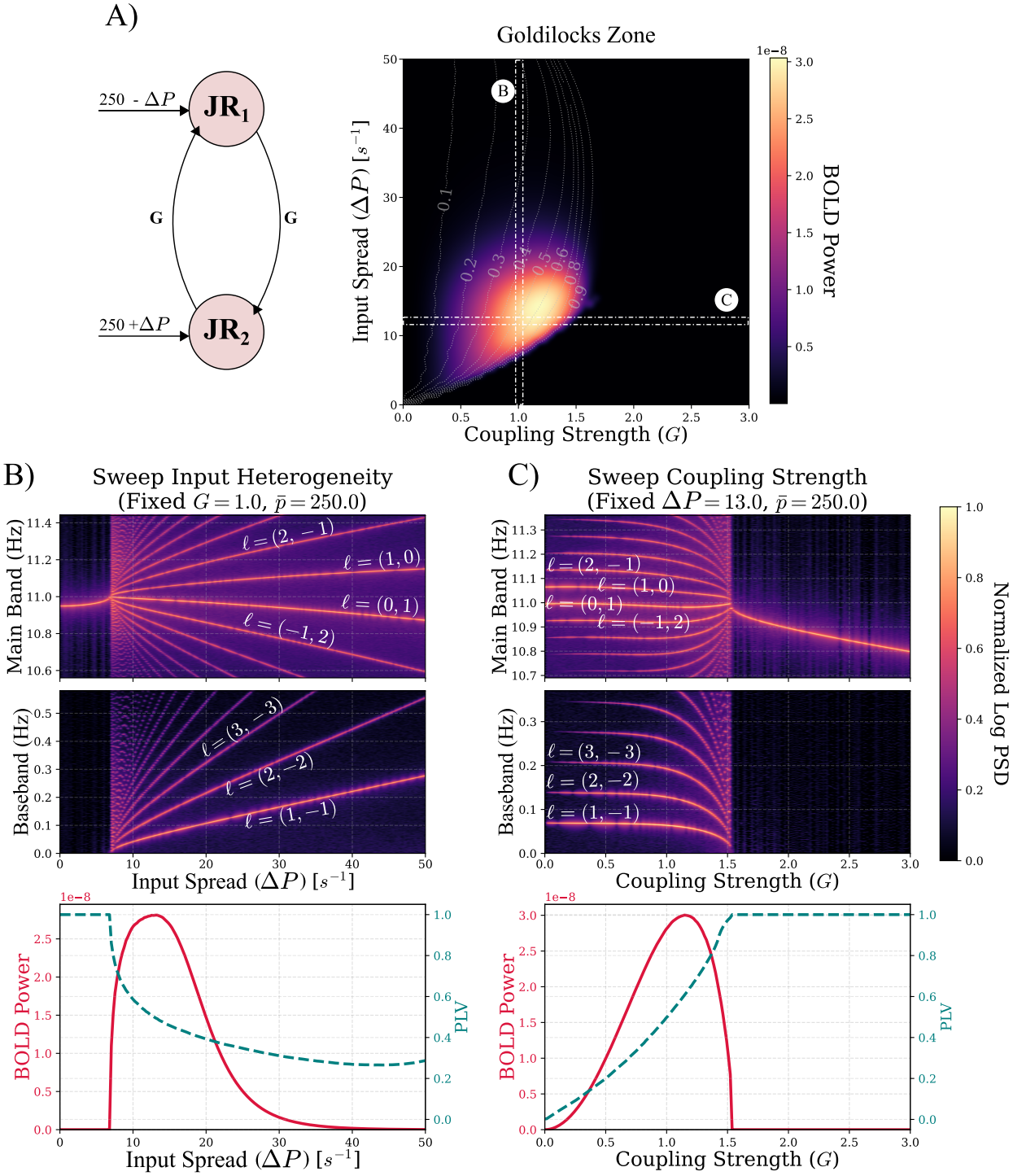
Boundaries of the BOLD-active zone in bidirectionally coupled Jansen–Rit columns. (A) Schematic of the symmetric coupling and BOLD power as a function of the coupling strength *G* and the input spread Δ*P* . The active region appears only where the intrinsic frequencies are different yet close enough to place difference-frequency products in the infra-slow band (ISB). (B) Sweep of the input spread Δ*P* at fixed coupling (*G* = 1). Spectrograms of the main band (top) and the baseband (middle) show the intermodulation lattice opening as the system leaves the 1:1 Arnold tongue (loss of phase locking, PLV *<* 1). BOLD power (bottom) peaks immediately after desynchronisation, when the carriers are nearly degenerate, and then decays as increasing detuning moves the difference-frequency products out of the ISB. (C) Sweep of the coupling strength *G* at fixed input spread (Δ*P* = 13 s^*−*1^). At low *G*, the detuning is too large for the beat to pass the haemodynamic filter. Increasing *G* pulls the carriers together, shifts the baseband ladder into the ISB and maximises BOLD power. Beyond a critical coupling, mutual entrainment forces phase locking (PLV = 1), the two-dimensional lattice collapses onto a one-dimensional harmonic series, and the infra-slow BOLD response is silenced.

To characterise the two boundaries of the Goldilocks zone, we performed two orthogonal sweeps through it (Figure 5B,C). With the coupling fixed at *G* = 1, increasing Δ*P* takes the system from the phase-locked regime, where the lattice is one-dimensional, to the desynchronisation transition. At this point the carriers are nearly degenerate but no longer entrained, and the difference frequencies enter the ISB. At larger Δ*P* the carriers separate and the difference frequencies are pushed beyond the haemodynamic cutoff. BOLD power follows this same sequence: it rises sharply at desynchronisation, where the PLV departs from unity, and decays to zero as the carriers separate. With the input spread fixed at Δ*P* = 13 s^−1^, increasing *G* crosses the same two boundaries in the opposite order. At low *G*, the coupling is too weak to pull the carriers close enough, so the difference frequencies remain above the cutoff and BOLD is null. As *G* increases, frequency pulling brings the difference frequencies into the ISB and BOLD power peaks. Beyond a critical coupling, the system enters the principal 1:1 Arnold tongue, the PLV jumps to unity, the lattice collapses and BOLD power drops to zero, as in the forced column.

### 4.3 Whole-brain emergence of infra-slow BOLD through nonlinear mixing

We finally consider a WBM of 74 JR nodes coupled through the CoCoMac-derived connectome (model, connectivity and inputs as described in Section 3.1). Sweeping the coupling *G* against the input spread Δ*P*, we identify the region in which infra-slow BOLD content emerges and test the sigmoid-driven IMD hypothesis by comparing alpha-band metrics with their infra-slow counterparts.

We compute four network-averaged metrics across the (*G*, Δ*P*) plane: the mean regional BOLD power, the mean alpha-band spectral entropy, the mean Kuramoto order parameter and the metastability (Section 3.2). The maps are shown in Figure 6A–D.

**Fig. 6.**
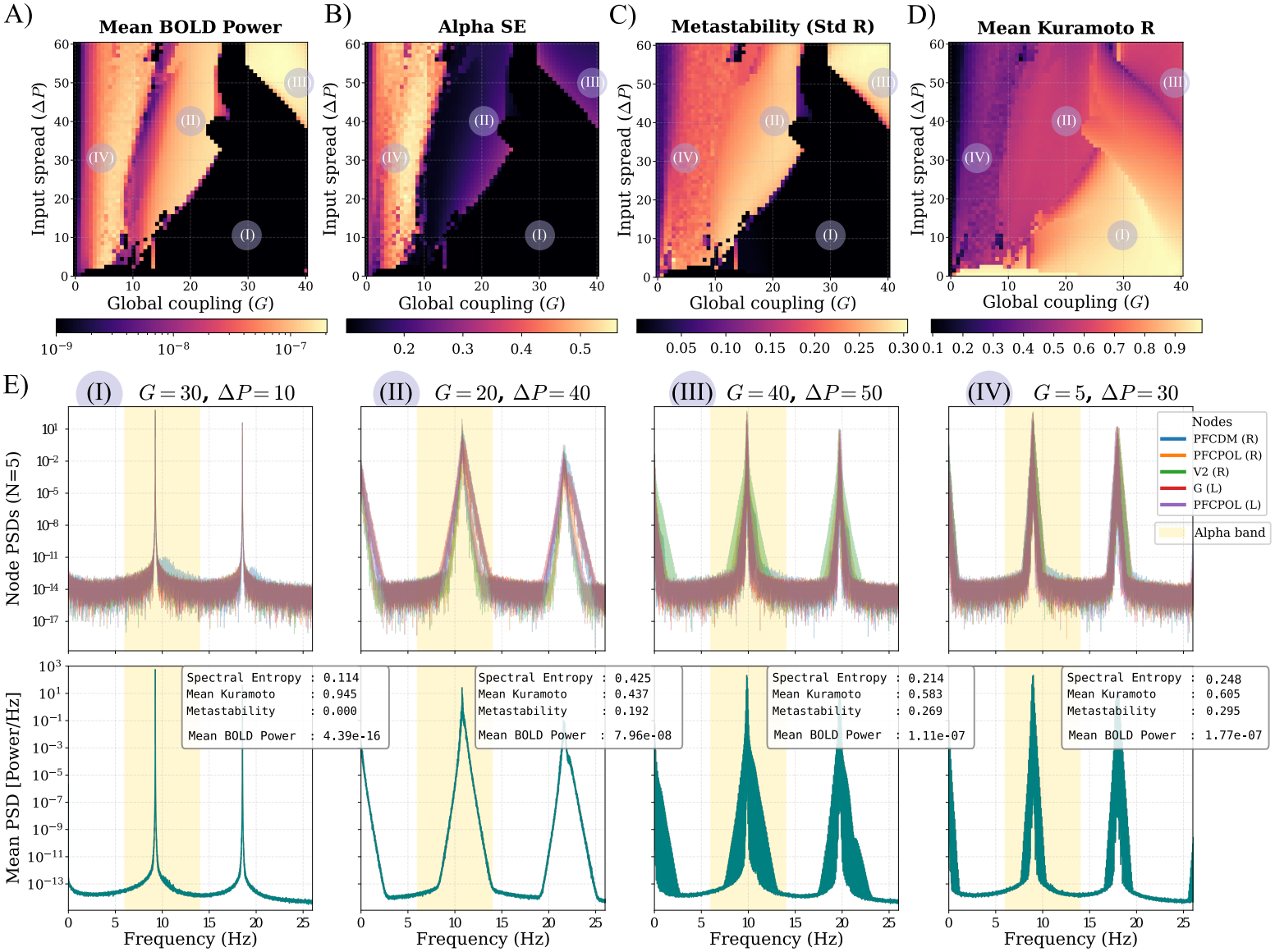
Alpha-band spectral entropy and metastability covary with infra-slow BOLD power in the whole-brain model. (A–D) Maps across the global coupling *G* and the input spread Δ*P* of the mean BOLD power (A), the mean alpha-band spectral entropy (B), the metastability (C) and the mean Kuramoto order parameter (D). Macroscopic BOLD power coincides with regions of high spectral entropy and high metastability, just outside the region of full phase synchronisation. The three quantities covary across the explored parameters. The intermodulation mechanism offers an explanation: frequency heterogeneity supplies the carriers whose difference frequencies fall in the infra-slow band, and phase fluctuations modulate the envelope that sets the amplitude of those components. (E) Power spectral densities (PSDs) of five representative nodes (top subpanels) and network-mean PSD (bottom subpanels) for the four parameter combinations (I–IV) marked in A–D. (I) In the fully synchronised state (*G* = 30, Δ*P* = 10 s^*−*1^), the spectra collapse onto a single sharp peak; without spectral diversity, the intermodulation mechanism cannot generate infra-slow power, and the BOLD response remains flat. (II–IV) In the BOLD-active, metastable regimes, the nodes oscillate at close but distinct frequencies. The nonlinear mixing of these carriers fills the baseband of each node with a dense ladder of intermodulation products in the infra-slow band, which is expressed in the BOLD signal.

The mean BOLD power map (Figure 6A) shows a sharp partition into a BOLD-silent region at high *G* and low Δ*P* and a BOLD-active region occupying the rest of the plane. The two regions closely match those of the spectral entropy and metastability maps.

We first compare the mean BOLD power and spectral entropy maps (Figure 6A and B). At high *G* and low Δ*P*, the network becomes globally entrained and all connected nodes lock onto a single frequency (Figure 6E, I). The system then lacks the frequency heterogeneity required for IMD, which is reflected in a near-zero mean alpha-band spectral entropy. With no alpha-band detuning available, no difference-frequency products are generated and, therefore, the BOLD signal is flat. In this scenario, the output spectrum of each node is confined to the harmonic lattice of the single locked frequency.

Outside this fully entrained corner, the network is in a state characterised by large BOLD power and high spectral entropy (Figure 6E, II-IV). The input spread Δ*P* prevents global locking and sustains a dense distribution of distinct instantaneous frequencies across the network, which produces the high mean spectral entropy. Detuned nodes interact continuously without synchronising and generate a rich intermodulation lattice whose low-order difference-frequency products fall in the ISB and translate into BOLD power.

BOLD expression remains robust even at very large Δ*P* . In the two-node model (Section 4.2), large input spreads silence the BOLD signal by pushing the single difference frequency beyond the cutoff of the Balloon–Windkessel model. In the whole-brain model, by contrast, the frequency–input relation of the JR model (Figure B.1) confines the intrinsic frequencies of all 74 nodes to a band below 1 Hz wide. Even at the largest spreads, the carriers therefore remain densely packed, and many pairs of nodes have differences below the cutoff that continue to feed the ISB. The BOLD signal can then be silenced only by removing the frequency heterogeneity altogether, that is, by driving the network into global synchronisation.

The two maps covary, and the IMD mechanism offers an explanation: when the network lacks alpha-band spectral diversity, no infra-slow products are generated and the BOLD signal is flat, whereas when spectral diversity is present, IMD transfers it to the ISB and BOLD fluctuations emerge. One technical clarification is required. Spectral entropy is, by construction, independent of amplitude (Section 3.2): two nodes with identically shaped spectra but very different powers have the same entropy but very different BOLD variances. However, because all nodes receive inputs drawn from the range 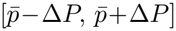, and the Jansen–Rit limit cycle amplitude is relatively insensitive to input variations within its central oscillatory regime (Grimbert and Faugeras 2006), amplitude deviations across the network remain small. Consequently, the spread of frequencies, rather than amplitude differences, remains the dominant factor determining BOLD power.

We next compare the mean BOLD power with the network metastability (Figure 6A and C). Each node integrates its intrinsic limit-cycle rhythm with the alpha-band oscillations it receives from its structural neighbours. The amplitude envelope of this aggregate input fluctuates with their instantaneous phase alignment: constructive interference during periods of high synchronisation (high *R*(*t*)) amplifies the envelope, whereas destructive interference attenuates it. The temporal variance of this local aggregate envelope is, therefore, expected to increase with the global network metastability *σ*_*R*_. The sigmoid transfers these envelope fluctuations into infra-slow power through IMD, at the pairwise difference frequencies |*ω*_*i*_ *− ω*_*j*_| (Section 2). Because greater metastability produces larger envelope fluctuations, it yields greater infra-slow power at the output of the sigmoid and, consequently, higher mean BOLD power, which offers an explanation for the covariation of the mean BOLD power and metastability maps.

## 5 Discussion

This work proposes and tests a mechanism for the emergence of ISOs in a WBM of oscillating JR nodes. The population sigmoid, which reflects the heterogeneous distribution of firing thresholds within neural populations, acts as a continuous-time frequency mixer and generates raw spectral power in the ISB from the intermodulation of slightly detuned fast carriers. A companion study (Ruffini et al. 2026a) examines how endogenous and externally supplied infra-slow activity, and its transmission between regions, shape BOLD functional connectivity in PING-like networks. A second companion study (Ruffini et al. 2026b) treats the same conversion mechanism when the fast carriers are imposed by external electric fields.

We now discuss how this IMD relates to existing network-level mechanisms of ISO emergence, how it generalises beyond the JR model, which empirical observations support it, and where the analysis reaches its current limits.

### Relation to network-level mechanisms of ISO emergence

Existing whole-brain models feed infra-slow content to the haemodynamic model in one of two ways: as the envelope of fast bands, obtained by rectification or as BLP (Ghosh et al. 2008; Cabral et al. 2014, 2022), or as raw spectral power in the neural signal (Deco et al. 2009; Cabral et al. 2011; Deco and Jirsa 2012; Deco et al. 2017b). Under IMD, these difference-frequency components arise locally, at each node, from the heterogeneous fast rhythms it receives. This mixing process already operates for two coupled nodes, or for a single node driven by an external oscillating input, without requiring the macroscopic network-level conditions relied upon by previous frameworks. However, in a PING-like network, a quadratic readout applied after integration did not reproduce the functional connectivity of the native network, in which mixing acts inside the dynamics (Ruffini et al. 2026a).

The metastability framework of Cabral and colleagues (Cabral et al. 2011, 2014, 2022) is the closest to the one proposed here. In that framework, the amplitude envelope of the fast carriers tracks the Kuramoto order parameter *R*(*t*), a dependence that our model reproduces as the match between metastability and mean BOLD power (Figure 6A and C). The two frameworks agree on this relationship because, in both, high phase alignment (large *R*(*t*)) produces a large multi-carrier envelope at each node. In the framework of Cabral and colleagues, however, the envelope is read out as the BLP of a delay-reduced collective rhythm, recovered post hoc with the Hilbert transform (Cabral et al. 2014, 2022). Under IMD, the sigmoid converts the same envelope into a raw infra-slow spectral line through its second-order curvature, with no delay and no collective frequency required. The two mechanisms are therefore separable in models: IMD predicts that ISOs survive the removal of conduction delays, whereas in the delay-driven account the timescale of the envelope is set by the delays.

In the simulated network, infra-slow power depends on the spread of carrier frequencies, not on the position of individual nodes relative to a local bifurcation: the nodes here sit on a stable limit cycle and are not tuned towards any bifurcation point. ISOs and BOLD appear outside the region of full synchronisation, where the nodes still oscillate at different frequencies; once the coupling locks them together, the heterogeneity disappears and so do the ISOs. The synchronisation transition therefore marks where the mechanism stops. In the two-column case as well as in the whole-brain model, the BOLD-active region is bounded by the same two limits, the haemodynamic cutoff and the locking threshold.

The persistence of BOLD at large input spreads in the whole-brain model (Figure 6A) illustrates how large networks naturally sustain the densely packed, near-degenerate carriers required to feed the ISB. In reality, cortical activity inherently provides such components: its spectral peaks are several hertz wide rather than single lines, generating difference tones that naturally fall into the ISB.

These results have practical consequences for whole-brain modelling. First, when the population nonlinearity is part of the simulated dynamics, the infra-slow content is already present in the firing rate, and rectifying the signal before the haemodynamic model is unnecessary. Second, the operating point of the sigmoid, usually chosen to obtain the desired fast dynamics, also sets the efficiency with which fast rhythms are converted into infra-slow power (by the magnitude of its second derivative at the operating point). Third, the heterogeneity of intrinsic frequencies across nodes, often removed by using identical local models, determines whether infra-slow power is generated. With row-normalised connectivity, as used here, identical nodes receive equal total input and admit a synchronous state, so no detuning is imposed. Infra-slow content by mixing then requires that the network desynchronise; if it reaches the synchronous state, another source, such as noise or delays, is needed. Without row normalisation, the unequal total input received by each node imposes a detuning, which can produce slow components even in a network of identical models, unless the coupling is strong enough to lock them (Lleal Custey et al. 2022).

### Generalisation beyond the Jansen–Rit model

The analysis is developed on JR nodes, but the mechanism is a property of the sigmoidal nonlinearity rather than of the specific model. Other rate-based NMMs that share this nonlinearity can generate ISOs by the same route, provided that their operating point breaks the symmetry of the sigmoid (see below). They differ only in the carrier band set by their intrinsic frequency.

Because the mechanism follows from the Taylor expansion of the nonlinearity, it is not restricted to the sigmoid: any static nonlinearity whose expansion about the operating point contains even-order terms produces difference tones. Next-generation mass models, such as the Montbrió–Pazó–Roxin (MPR) model (Montbrió et al. 2015), replace the static sigmoid with coupled equations for the mean firing rate *r* and the mean membrane potential *v*, derived from networks of quadratic integrate-and-fire neurons (Coombes and Byrne 2019). While their quadratic terms provide an alternative conversion route to generate difference-frequency firing-rate responses under two-tone forcing, the mechanism is more complex than a static map: the effective mixing gain depends heavily on both the frequency and the operating point (Montbrió et al. 2015; Ruffini et al. 2026b). Whether a network of MPR populations generates autonomous infra-slow activity has not been tested and remains open (Ruffini et al. 2026a).

As Section A.7 shows, an odd nonlinearity, such as the sigmoid about its inflection point, generates difference-frequency components only at a biased operating point. When the system operates at the centre of symmetry of the nonlinearity, the Taylor expansion contains only odd terms, and difference tones, which require even orders, cannot be created (assuming incommensurate carriers). The decisive factor is therefore the parity of the nonlinearity about the operating point. A purely odd nonlinearity produces no difference tones at its centre of symmetry, but acquires an effective even-order term once the operating point is displaced. Intuitively, the response then stretches peaks and troughs asymmetrically, which produces variations of the mean level encoded in the difference terms. Therefore, any odd nonlinearity that operates away from such a symmetry point generates difference tones. Section A.10 illustrates this effect with a minimal cubic example, a real scalar system with a displaced operating point. The example does not carry over directly to a Stuart–Landau network: the Hopf normal form has no quadratic source about its centre (Ruffini et al. 2026b), and calibrated noise-free Stuart–Landau networks with first-order transmission produced negligible infra-slow power, without excluding symmetry-broken variants (Ruffini et al. 2026a). More generally, an even-order term at the operating point is necessary for difference tones but does not by itself establish autonomous infra-slow activity in a network. That depends on the carriers the dynamics produce, on whether they lock, and on the feedback of the slow component, and it must be analysed model by model.

### Empirical support from steady-state evoked potentials and temporal interference stimulation

Two lines of stimulation research provide empirical grounding for the IMD mechanism at the mesoscopic scale.

Steady-state visually evoked potentials (SSVEPs) offer classical evidence of frequency mixing in the brain. When two flickering visual stimuli are presented simultaneously at fundamental frequencies *f*_1_ and *f*_2_, the resulting electroencephalographic (EEG) responses contain power not only at these fundamentals and their harmonics, but also at intermodulation frequencies of the form *mf*_1_ *± nf*_2_ (Zemon and Ratliff 1984; Regan and Regan 1988; Norcia et al. 2015). These components emerge when a neural population combines several inputs through a nonlinearity (Norcia et al. 2015; Labecki et al. 2016), and they are therefore used as objective markers of cortical integration in diverse paradigms, including illusory-shape perception (Alp et al. 2016), attention to multiple objects (Kim et al. 2017) and local interactions between nearby flicker frequencies in the visual cortex (Liza and Ray 2022). Our mechanism for ISO generation thus rests on an effect documented since the 1980s, with one change of setting: we propose that the mixing occurs internally, among the fast rhythms that a region receives from its structural neighbours. When these rhythms differ by less than 0.1 Hz, the difference tones generated by the sigmoid fall in the ISB.

Temporal interference (TI) stimulation offers a complementary line of evidence. In TI, two high-frequency electric fields with slightly detuned carrier frequencies are applied non-invasively, producing a beat at their difference frequency (Grossman et al. 2017). Provided that the induced high-frequency carriers successfully reach and drive the target neuronal populations, the neuromodulatory effect depends on the ability of the neural tissue to respond to this difference frequency rather than to the carriers themselves, that is, to demodulate the beat, which requires a nonlinear response of neurons and networks (Grossman et al. 2017; Esmaeilpour et al. 2021). The same logic applies to our model. In TI, the beat is set by two external fields; in our model, it is set by the superposition of the fast rhythms that a region receives from its neighbours. In both cases, a neural nonlinearity demodulates the beat, and in our case the recovered difference frequencies are the ISOs (the application of the IMD framework to TI is treated in Ruffini et al. 2026b).

Both lines of evidence concern exogenous carriers, flicker in SSVEPs and applied fields in TI, and in both the cortex produces, through its intrinsic nonlinearity, a difference-frequency response that its inputs do not contain. This supports the view that the nonlinear mixing step on which our mechanism rests is a property of neural tissue, although in SSVEPs the intermodulation could arise at any stage of the visual pathway rather than in the cortex itself. Our contribution is to apply it to endogenous carriers: the fast rhythms that a region receives from its neighbours form a beat that the sigmoid both expands into integer combinations, as in SSVEPs, and demodulates to baseband, as in TI, yielding the ISO.

### Biological implications

In humans, the phase of infra-slow fluctuations is correlated with the amplitude of faster rhythms and predicts stimulus detection (Monto et al. 2008). During sleep, ISOs are synchronised with faster activity and with interictal events (Vanhatalo et al. 2004), and the phase of infra-slow EEG activity is related to corticomotor excitability probed with transcranial magnetic stimulation (de Goede and van Putten 2019). These findings are usually interpreted within the hierarchical view of brain rhythms, in which the phase of a slower rhythm modulates the excitability of faster ones. This hierarchy has been demonstrated for delta, theta and gamma activity (Lakatos et al. 2005) and reviewed by Canolty and Knight (2010).

Candidate slow generators for this hierarchy exist. In vitro, thalamic ISOs depend on astrocytic ATP signalling (Lőrincz et al. 2009), and arousal-related global waves organise infra-slow activity across the brain (Raut et al. 2021). In sleeping mice and humans, 0.02 Hz oscillations of sleep-spindle power, coordinated with hippocampal ripple activity and heart rate, divide non-rapid-eye-movement sleep into periods of different arousability (Lecci et al. 2017). Scalp infra-slow potentials also contain non-neuronal components (Voipio et al. 2003), which limits what scalp recordings can reveal about neuronal generators.

Whether infra-slow phase–amplitude coupling reflects such a generator is, however, an inference. Under IMD, the infra-slow rhythm can instead arise as a by-product of the fast rhythms, which reverses the direction of this interpretation. The locking between slow phase and fast amplitude then requires no slow generator; it follows algebraically. The methodological literature shows that a static nonlinearity can produce apparent phase–amplitude coupling without any interaction between oscillators, squaring a signal being a standard example (Aru et al. 2015); see also Hyafil (2015) for related pitfalls. In that literature, this effect is treated as a confound to be excluded. Here, the nonlinearity is the population transfer function itself, so that the coupling is a property of the neural population rather than an analysis artefact. Phase–amplitude coupling alone therefore cannot discriminate a top-down modulator from a bottom-up by-product of the fast dynamics. The available data are therefore compatible with a bidirectional picture in which slow generators and bottom-up intermodulation coexist and may interact.

The IMD mechanism does not account for the phase of this coupling. A static nonlinearity locks the slow component to the envelope with zero lag, in phase or in antiphase depending on the sign of the curvature at the operating point, whereas detection is highest on the rising phase of the infra-slow cycle, and the amplitudes of faster rhythms are also locked to that phase (Monto et al. 2008). A lag of this kind could arise from processing stages downstream of the neural signal or from elements absent from the model, and it remains an open question.

The framework is also consistent with the involvement of several rhythms in resting-state networks. At second order (*n*_min_ = ∑_*q*_ |*l*_*q*_| = 2, which generates difference and sum lines; Section A.7), carriers closer than 0.1 Hz, which in practice lie within the same band, produce difference tones in the ISB, whereas carriers in different bands differ by several hertz and do not. At this order, each band therefore writes its own envelope into the ISB separately. However, higher-order products can couple different bands. At third order (*n*_min_ = 3), a product such as 2*f*_1_ *− f*_2_ falls in the ISB when *f*_2_ lies within about 0.1 Hz of 2*f*_1_, that is, when the carriers approach a 2:1 ratio. At fourth order (*n*_min_ = 4), the sum or difference of two within-band beats, for example (*f*_*a*1_ *− f*_*a*2_) *±* (*f*_*b*1_ *− f*_*b*2_), can fall in the ISB with no special relation between the bands. Both are expected to be weaker than the second-order products, because under the convergence condition the contribution of order *n* is bounded by a geometric factor that decreases with *n* (Section A.8). Therefore, to leading order, regional BOLD reflects the sum of the band-specific second-order contributions, and it is expected to correlate with the envelopes of several bands. This aligns with empirical observations: each resting-state network correlates with the envelopes of a specific combination of rhythms from the delta to the gamma band (Mantini et al. 2007). Furthermore, in a visual attention task, gamma BLP on the one hand, and alpha and beta BLP on the other, contribute independently and with opposite signs to BOLD variance (Scheeringa et al. 2011). Under the intermodulation framework, opposite-signed contributions require that the different bands are carried by distinct neural populations operating on opposite sides of the sigmoid’s inflection point, as a single population would contribute every band’s envelope with the same sign (dictated by its second derivative, *S*^′′^). This requirement for distinct generators within a region is supported by data: individual areas express more than one independent spectral mode (Keitel and Gross 2016), and WBMs with several frequency generators per area fit the envelope structure of magnetoencephalographic (MEG) data better than single-frequency models (Deco et al. 2017a), although neither study addresses the operating points of these generators.

### Limitations and future work

The spatial structure of the generated infra-slow activity remains open in this analysis. Envelope correlations have band-specific topographies (Hipp et al. 2012), and under IMD the network associated with a band should consist of the regions that share carriers in that band. Whether the spatial organisation of this generated infra-slow activity matches empirical resting-state networks remains to be tested. The companion study (Ruffini et al. 2026a) examines how infra-slow activity shapes BOLD functional connectivity in PING-like networks.

A second open question is the role of stochastic noise, which our deterministic simulations do not include. Noise can supply infra-slow activity without any mixing of fast carriers: external noise that already contains slow power drives infra-slow fluctuations directly. Mixing and the direct supply of slow power are therefore distinct sources of infra-slow activity. The companion study compares a noise-free network that generates infra-slow activity by gamma mixing with a noise-driven network that receives it, and finds different functional connectivity (Ruffini et al. 2026a). How the two sources combine within one network remains open.

Finally, our simulations are delay-free, so the specific effect of coupling delays on the emergence and spatial organisation of ISOs remains to be tested.

## 6 Conclusion

In whole-brain models, ISOs can emerge from the intermodulation of the fast rhythms associated with mesoscopic electrical activity. The mixing operation carries a strong biological interpretation: the population nonlinearity that performs it reflects the distribution of firing thresholds across the underlying neurons. We therefore propose that the mechanism may be rooted in the biology of the mesoscopic scale rather than in the specifics of the model. The mechanism is deterministic, local to each population, and requires that detuned carriers reach the same population without fully synchronising, and that the local sigmoid operates away from its centre of symmetry. Under this framework, the infra-slow rhythm can arise as a bottom-up by-product of fast dynamics, rather than acting exclusively as a top-down pacemaker.

The nonlinear mixing on which the mechanism rests has been observed empirically, with exogenous carriers, in steady-state evoked potentials. It need not be the only source of infra-slow activity in the brain, and may coexist with others. The framework makes predictions that can be tested via simultaneous electrophysiology and fMRI: if strong stimulation entrains two connected regions to slightly detuned frequencies, their interaction should produce an infra-slow component (and thus a BOLD response) at their difference in each region, whereas strong stimulation at a common frequency should not.

## Supplementary information

The appendices contain the spectral theory of the population nonlinearity with its numerical validation and a minimal cubic example (Appendix A), the Jansen–Rit model parameters and frequency–input relation (Appendix B), the whole-brain model connectivity matrix used (Appendix C), the Balloon–Windkessel model (Appendix D), and the full simulation and analysis settings with an integration step-size check (Appendix E).

## Declarations

### Funding

This work has received funding from the European Research Council (ERC) under the European Union’s Horizon 2020 research and innovation programme (Grant Agreement No. 855109; ERC-SyG 2019) and from FET under the European Union’s Horizon 2020 research and innovation programme (Grant Agreement No. 101017716).

### Competing interests

A. Just and B. Mercadal work for Neuroelectrics, a company that develops transcranial electrical stimulation technology. G. Ruffini is a co-founder of Neuroelectrics. All authors are affiliated with Neuroelectrics.

### Ethics approval and consent to participate

Not applicable.

### Consent for publication

Not applicable.

### Data availability

No experimental data were used in this study. All results are generated by the simulations described in the article.

### Materials availability

Not applicable.

### Code availability

The code used to generate the results is available from the corresponding author on reasonable request.

### Author contribution

**A. Just**: Conceptualization, Methodology, Software, Formal analysis, Investigation, Validation, Visualization, Writing – original draft, Writing – review & editing. **B. Mercadal**: Conceptualization, Methodology, Software, Supervision, Writing – review & editing. **G. Ruffini**: Conceptualization, Funding acquisition, Project administration, Supervision, Writing – review & editing.

## Appendix A Spectral theory of the population nonlinearity

The proposed mechanism rests on a single mathematical fact: a static sigmoid driven by a sum of cosines returns a sum of cosines whose frequencies are integer combinations of the input frequencies. This appendix makes that statement precise and quantitative. We first collect the elementary identities used in the derivation (Section A.2) and then prove the closed-form spectral expansion, which is the main result (Section A.4). Its structure gives the frequency lattice (Section A.5), and collecting the coefficient of a fixed line gives its amplitude (Section A.6). The parity of these amplitudes yields the selection rule that links the difference-frequency family to the operating point (Section A.7). We then regroup the amplitudes by order and collapse them into a compact form (Section A.8), validate the expansion numerically (Section A.9) and show, with a cubic example, that the selection rule depends on the operating point rather than on the global form of the nonlinearity (Section A.10).

### A.1 Setup and notation

The population firing-rate function is the scaled logistic sigmoid of Equation (3), which in this appendix we denote by *S*,

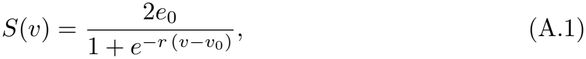

with half-maximal firing rate *e*_0_ *>* 0, steepness *r >* 0 and threshold *v*_0_ (the slope at the inflection point being *e*_0_*r/*2). This transfer function is shared by the Jansen–Rit and Wilson–Cowan families (Wilson and Cowan 1972; Freeman 1975; Jansen and Rit 1995). The input is a biased sum of *Q* cosines,

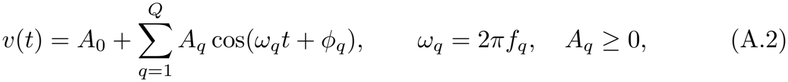

which represents the aggregate fast drive at a node: its own carrier together with the carriers relayed by its structural neighbours. The constant *A*_0_ is the mean operating level, and we define the *effective bias*

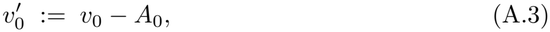

the signed distance from the operating point to the firing threshold. This single quantity, rather than *v*_0_ and *A*_0_ separately, controls the entire spectral structure. We collect the carrier parameters in the frequency and phase vectors ω = (*ω*_1_, …, *ω*_*Q*_) and ϕ = (*ϕ*_1_, …, *ϕ*_*Q*_).

### A.2 Elementary identities

The derivation combines four standard identities.

*(T1) Binomial theorem*. For *a, b ∈* ℝ and *N ∈* ℕ,

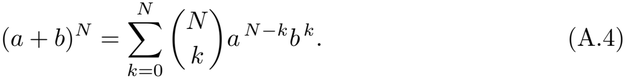

Expanding the *N* -th power of a two-term sum produces all monomials *a*^*N*−*k*^*b*^*k*^ whose exponents sum to *N*, indexed by the single integer *k*. We use it in Step 1 to split the total power between the oscillating part and the bias.

*(T2) Multinomial theorem*. For real *x*_1_, …, *x*_*Q*_ and *n ∈* ℕ (Abramowitz and Stegun 1964, Equation 24.1.2),

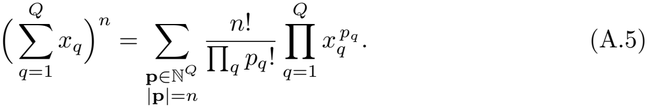

Expanding the *n*-th power of a sum of *Q* terms produces every monomial 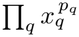 whose exponents sum to *n*. Each monomial is labelled by a power vector **p** = (*p*_1_, …, *p*_*Q*_) *∈* ℕ^*Q*^, where *p*_*q*_ is the exponent carried by term *q*, and the constraint |**p**| := ∑_*q*_ *p*_*q*_ = *n* fixes the total degree. The nonlinear order *n* is thus the total exponent to be distributed among the *Q* terms, and the sum runs over all such distributions. We use it in Step 2.

*(T3) Power reduction of a cosine*. For *p ∈* ℕ (Gradshteyn and Ryzhik 2007, Equation 1.320.5),

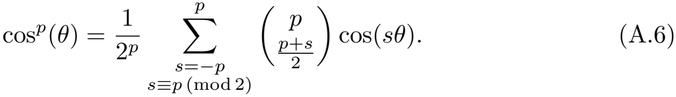

Raising a cosine to the power *p* produces harmonics cos(*sθ*) at integer multiples *s* of its frequency, with |*s*| *≤ p* and *s* of the same parity as *p*. We use it in Step 3 to convert each carrier, raised to its exponent *p*_*q*_, into a set of harmonics of that carrier.

*(T4) Product of cosines*. For any real angles *θ*_1_, …, *θ*_*Q*_, repeated application of 2 cos *a* cos *b* = cos(*a − b*) + cos(*a* + *b*) gives

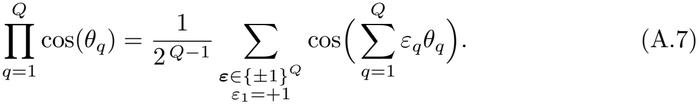

Multiplying *Q* cosines produces cosines at every signed sum ∑ _*q*_ *ε*_*q*_*θ*_*q*_ of the individual angles, one for each sign pattern ε *∈* {*±*1} ^*Q*^; fixing *ε*_1_ = +1 keeps a single representative of each pair *±*ε, which give the same term because the cosine is even. We use it in Step 4 to merge the harmonics of the individual carriers into single cosines at the combination frequencies.

### A.3 Analytic expansion of the transfer function

The sigmoid is analytic and admits a power series about its threshold. Writing *ψ*(*x*) = (1 + *e*^−*x*^)^−1^ for the standard logistic function, the identity 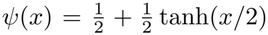 together with the Bernoulli-number series of tanh (Abramowitz and Stegun 1964, Equation 4.5.64) gives, after the substitution *z* = *x/*2 and reindexing,

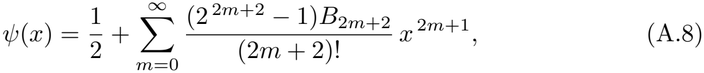

where *B*_2*m*+2_ are the Bernoulli numbers. Only odd powers appear because 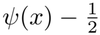 is an odd function. Substituting *x* = *r*(*v − v*_0_) into *S*(*v*) = 2*e*_0_ *ψ*(*r*(*v − v*_0_)) yields

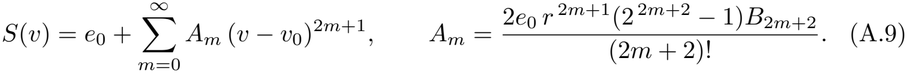

The singularities of *ψ* closest to the origin are the poles at *x* = ± *iπ*, so the series in Equation (A.8) has radius of convergence *π*, and the series in Equation (A.9) converges for |*r*(*v−v*_0_)| *< π*. Along the trajectory in Equation (A.2), 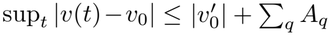, so the condition

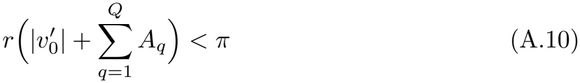

ensures that Equation (A.9) converges absolutely and uniformly in *t*. This is the standing assumption of this appendix; it justifies the term-by-term reduction and the rearrangements performed below.

### A.4 Main result: the spectral expansion

We can now state the central result: the image of a sum of cosines under the sigmoid is again a sum of cosines, with explicitly computable coefficients.

#### Theorem 1

(Spectral expansion of the sigmoid) *Let S be the sigmoid in Equation* (A.1) *and v*(*t*) *the biased multitone input in Equation* (A.2), *and assume the convergence condition in Equation* (A.10). *Then*

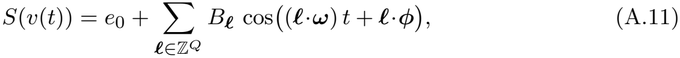

*where each integer vector l* = (*l*_1_, …, *l*_*Q*_) *∈* ℤ^*Q*^ *indexes a combination line whose frequency and phase are the inner products* 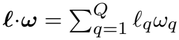 *and* 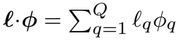. *The coefficient of each line is*

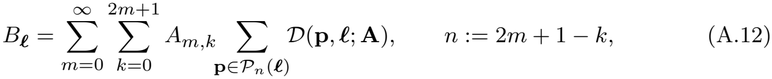

*where*

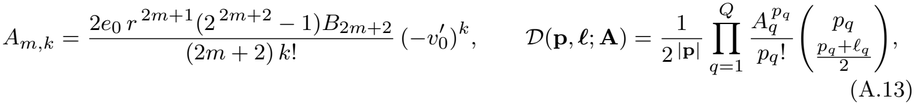

*and the inner sum runs over the admissible power allocations of order n*,

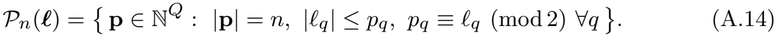

*The series in Equation* (A.11) *converges absolutely and uniformly in t*.

*Proof* We transform the analytic expansion in Equation (A.9) into a sum of cosines in four steps, applying one identity of Section A.2 at each step.

*Step 1 (separate the bias, by T1)*. Write the argument of the *m*-th term as 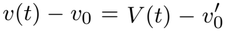, where *V* (*t*) = ∑_*q*_ *A*_*q*_ cos(*ω*_*q*_*t* + *ϕ*_*q*_) is the purely oscillating part. The binomial theorem in Equation (A.4) with *a* = *V* (*t*), 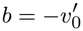 and *N* = 2*m* + 1 gives

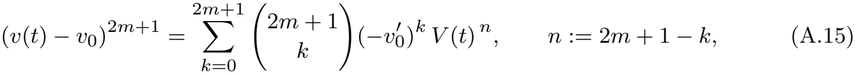

so that the bias enters only through the scalar 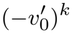, and *n* is the order of the remaining power of the signal.

*Step 2 (distribute the order across carriers, by T2)*. The multinomial theorem in Equation (A.5) applied to *V* (*t*)^*n*^ gives

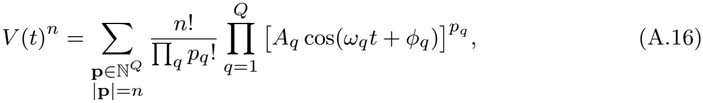

where the power vector **p** = (*p*_1_, …, *p*_*Q*_) *∈* ℕ ^*Q*^ assigns a non-negative exponent *p*_*q*_ to each carrier and |**p**| := ∑_*q*_ *p*_*q*_ is its total order. Each summand is a product of powers of cosines, one per carrier, with exponents summing to *n*.

*Step 3 (linearise each carrier, by T3)*. Reducing each factor 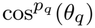, with *θ*_*q*_ = *ω*_*q*_*t*+*ϕ*_*q*_, by Equation (A.6) gives

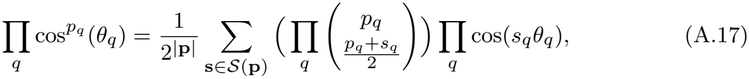

where **s** = (*s*_1_, …, *s*_*Q*_) runs over *S* (**p**) = *{***s** *∈* ℤ^*Q*^ : |*s*_*q*_| *≤ p*_*q*_, *s*_*q*_ *≡ p*_*q*_ (mod 2) *∀ q}* . Each carrier has become a set of integer harmonics.

*Step 4 (merge into single cosines, by T4)*. Each product ∏_*q*_ cos(*s*_*q*_*θ*_*q*_) in Equation (A.17) is a product of *Q* cosines, which Equation (A.7) linearises into a single sum of cosines,

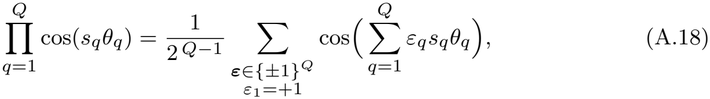

with one term per sign pattern ε. Substituting Equation (A.18) into Equation (A.17) places this sum over ε inside the sum over **s** *∈ S*(**p**),

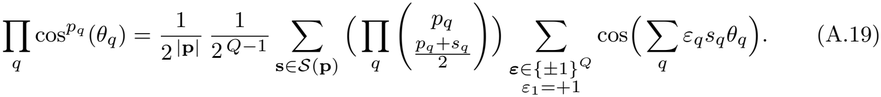

For each fixed ε, the substitution **s** *↦* ε *⊙* **s** (componentwise product) is a bijection of *S*(**p**) onto itself: the set is symmetric under sign changes of any component, and the weight 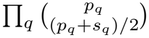 is even in each *s*_*q*_, because 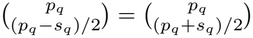 . Under this substitution the inner sum over ε becomes independent of ε, so its 2^*Q*−1^ terms are identical and their sum cancels the prefactor 2^−(*Q*−1)^. This yields the identity without duplicated terms

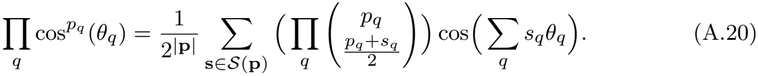

*Assembly*. Substituting Equations (A.15), (A.16) and (A.20) into Equation (A.9), and simplifying the constants with 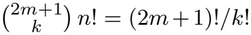 and (2*m* + 2)!*/*(2*m* + 2) = (2*m* + 1)!, gives

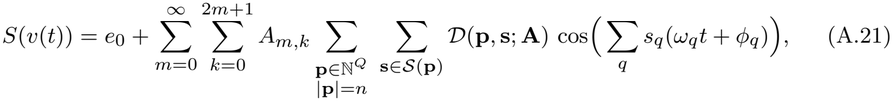

with *A*_*m,k*_ and *D* as in Equation (A.13).

Each summand in Equation (A.21) is a cosine at frequency **s** *·* ω and phase **s** *·* ϕ, indexed by the harmonic vector **s** *∈ S* (**p**). A given combination *l* is, however, produced by many summands: different allocations **p**, and allocations belonging to different signal orders *n* = 2*m* + 1 *− k*, can all lead to the same **s** = *l*. The amplitude of the line at *l ·* ω is obtained by collecting all these contributions, that is, by fixing *l* and summing over all blocks and all allocations that generate it. This gives the coefficient in Equation (A.12), whose inner sum is restricted to the set in Equation (A.14): the ways of distributing the total order *n* among the *Q* carriers as exponents *p*_*q*_ that form the line *l*. Equivalently, **p** *∈ P* _*n*_(*l*) if and only if *l ∈ S* (**p**). Carrying this out for every *l ∈* ℤ^*Q*^ produces Equation (A.11). The rearrangement is justified by the absolute convergence of Equation (A.9) under Equation (A.10), which also ensures the absolute and uniform convergence of Equation (A.11). □

The structure of the coefficient *B*_***l***_, the orders that contribute to it and its symmetry are analysed in Section A.6.

### A.5 The frequency lattice

The structural content of Theorem 1 follows directly from the index set of Equation (A.11).

#### Corollary 1

(Intermodulation lattice) *Under the condition in Equation* (A.10), *the spectrum of S*(*v*(*t*)) *is contained in the integer lattice of the input frequencies*,

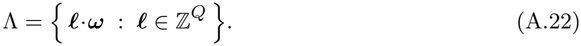

*No frequency outside* Λ *appears, for any number of carriers and any operating point*.

*Proof* Every term of Equation (A.11) is a cosine at a frequency *l·*ω with *l ∈* ℤ^*Q*^. □

This is the qualitative statement on which the mechanism rests: a sum of fast carriers passed through the sigmoid produces energy only at integer combinations of their frequencies. The following sections quantify how much energy each combination carries.

### A.5 Line amplitudes

#### Structure of the sums

Equation (A.12) gives the amplitude of every line. The outer double sum runs over the blocks of the Taylor expansion. The index *m* labels the order of the expansion: the *m*-th term of Equation (A.9) is the power (*v − v*_0_)^2*m*+1^, so *m* selects a single odd power 2*m* + 1 of the input. Within that power, the binomial split of Step 1 separates the bias, and the index *k* counts how many of the 2*m*+1 factors are taken by the constant bias 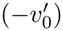; the remaining *n* = 2*m* + 1*− k* factors form the signal power *V* (*t*)^*n*^. For fixed *m, k* therefore ranges from 0 to 2*m* + 1, and the signal order *n* correspondingly decreases from 2*m* + 1 to 0: each factor taken by the bias lowers by one the order available to the carriers. The quantity *n* is thus the effective nonlinear order acting on the input and, rather than *m* alone, it determines which lines a block can reach.

#### Two-factor structure

Every admissible block contributes to the coefficient in Equation (A.12) a product of two factors of separate origin (Equation (A.13)). The Taylor factor *A*_*m,k*_ carries the nonlinearity: the *A*_*m*_ of Equation (A.9) are the Taylor coefficients of the sigmoid at its threshold *v*_0_, and the factor 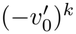 encodes the offset of the operating point from that threshold. The combinatorial factor *D*(**p**, *l*; **A**) carries the input: it weights the line by the carrier amplitudes raised to their allocated exponents, 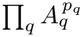, times the multinomial and power-reduction factors that count the ways in which that allocation forms *l*. The amplitude *B*_***l***_ is therefore the sum, over every Taylor block and every compatible allocation, of the strength of the nonlinearity at each order times the combinatorial weight with which that order feeds the line. The amplitudes have the following symmetry.

##### Proposition 1

(Symmetry and one-sided amplitude) *The coefficients satisfy B*_−***l***_ = *B*_***l***_ *for all l ∈* ℤ^*Q*^. *Consequently, the indices ± l contribute identical terms to Equation* (A.11). *Assuming the carrier frequencies* ω *are incommensurate (linearly independent over the rationals), the line at frequency* |*l ·* ω| *has one-sided amplitude* 2*B*_***l***_ *for l* ≠ **0**, *and the mean level is e*_0_ + *B*_**0**_.

*Proof* In *D* (Equation (A.13)), the only dependence on *l* is through the binomial coefficient 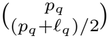, which is invariant under *l*_*q*_ *↦ −l*_*q*_ because 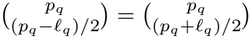 ; the admissibility constraints in Equation (A.14) are also invariant. Every term of Equation (A.12) is therefore unchanged under *l ↦ −l*, which gives *B*_−***l***_ = *B*_***l***_. Because the cosine is even, the *l* and *−l* terms of Equation (A.11) are the same function of *t*; adding the two equal coefficients gives the stated one-sided amplitude, whereas *l* = **0** is its own image and contributes *B*_**0**_ once. □

If the carrier frequencies ω were commensurate (i.e., rationally related, meaning there exists a non-zero integer vector *l* such that *l ·* ω = 0), the one-to-one mapping from the index vector *l* to the absolute combination frequency |*l ·* ω| would break down. This would lead to two spectral consequences. First, non-zero indices would satisfy *l ·* ω = 0, meaning the mean level (DC component) of the output would require summing over every combination that yields zero: *e*_0_ + ∑_***l***·***ω***=0_*B*_***l***_. Second, multiple distinct index pairs *±l* could map to the exact same absolute frequency Ω *>* 0, requiring the total one-sided amplitude for Ω to be the coherent sum of all such coincident terms: 2 ∑_|***l***·***ω***|=Ω_ *B*_***l***_. Assuming incommensurate carriers simplifies the spectrum by isolating each intermodulation product to a unique line on the lattice, ensuring amplitudes do not collapse onto shared frequencies.

### A.7 Parity selection and the operating point

#### Admissible orders

The inner sum of Equation (A.12) is empty for some orders. The constraints in Equation (A.14) require each exponent to satisfy *p*_*q*_ *≥* |*l*_*q*_| and *p*_*q*_ *≡ l*_*q*_ (mod 2), because a carrier raised to the power *p*_*q*_ reaches its *l*_*q*_-th harmonic only under these conditions (T3). An order *n* that is too small or has the wrong parity therefore admits no allocation and contributes nothing to *l*. The orders that do contribute, denoted *N* (*l*), are given by Lemma 1.

##### Lemma 1

(Admissible orders of a line) *For l ∈* ℤ^*Q*^, *define its total multiplicity*

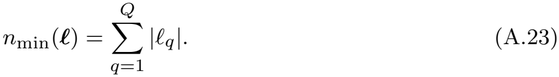

*The allocation set P*_*n*_(*l*) *of Equation* (A.14) *is non-empty if and only if*

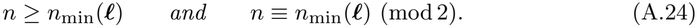

*The contributing orders therefore form the arithmetic progression*

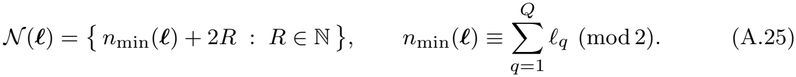

*Proof Necessity*. If **p** *∈ P*_*n*_(*l*), summing the lower bounds *p*_*q*_ *≥* |*l*_*q*_| over *q* gives *n* = |**p**| *≥ ∑*_*q*_ |*l* _*q*_ | = *n*_min_(*l*): an order below the total multiplicity cannot supply enough factors to reach every harmonic required by *l*. Summing the parities *p*_*q*_ *≡ l*_*q*_ (mod 2) gives *n ≡ ∑*_*q*_ *l*_*q*_ (mod 2), and since |*l*_*q*_| *≡ l*_*q*_ (mod 2), this is *n ≡ n*_min_(*l*) (mod 2): an order of the wrong parity admits no allocation, because factors are added to a carrier in parity-preserving steps.

*Sufficiency*. Given *n ≥ n*_min_(*l*) with *n ≡ n*_min_(*l*) (mod 2), write *n* = *n*_min_(*l*) + 2*R* and set *p*_*q*_ = |*l*_*q*_| for *q ≥* 2 and *p*_1_ = |*l*_1_| + 2*R*, that is, place the surplus 2*R* on the first carrier. Then *p*_*q*_ *≥* |*l*_*q*_| and *p*_*q*_ *≡ l*_*q*_ (mod 2) for every *q*, and |**p**| = *n*, so **p** *∈ P*_*n*_(*l*). Because the surplus is even, it preserves both the lower bound and the parity of *p*_1_, so the first carrier still reaches the harmonic *l*_1_ (T3) and the line *l* remains reachable. Hence *P*_*n*_(*l*) is non-empty exactly for *n ∈ n*_min_(*l*) + 2ℕ. □

#### Role of the operating point

Because the bias enters the coefficient through the factor 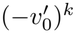 in *A*_*m,k*_, it determines which Taylor blocks, and hence which lines, survive. Combined with Lemma 1, this gives the following result.

##### Corollary 2

(Parity selection by the operating point) *Assume A*_*q*_ *>* 0 *and e*_0_, *r ≠* 0. *The bias enters the coefficient in Equation (A.12) only through the factor*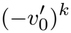 *in A*_*m,k*_, *and, by Lemma 1, a line l is fed only by orders n ≡ ∑*_*q*_ *l*_*q*_ (mod 2). *Hence:*

i. *at the centred operating point* 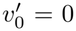, *only the blocks with k* = 0 *survive, so only odd orders n* = 2*m* + 1 *occur; a line with ∑*_*q*_ *l*_*q*_ *even then has no admissible order and B*_***l***_ = 0, *whereas a line with ∑* _*q*_ *l*_*q*_ *odd has B*_***l***_ ≠ 0 *generically;*
ii. *at a biased operating point* 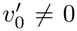, *blocks of both parities of k survive, so orders of both parities occur and every line is fed from its own n*_min_(*l*) *upwards; hence B*_***l***_ ≠ 0 *generically for all l*.

*Proof* By Lemma 1, the orders feeding *l* all have the parity of *∑*_*q*_ *l*_*q*_ ; it remains to determine which of these orders the bias makes available. Because 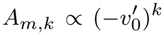, the block (*m, k*) survives if and only if *k* = 0 or 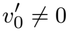.

i. At 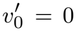, only *k* = 0 survives, which gives odd orders *n* = 2*m* + 1. A line with *∑*_*q*_*l*_*q*_ even requires even orders (Lemma 1), which are absent, so *B*_***l***_ = 0. A line with *∑*_*q*_*l*_*q*_ odd is fed at its minimal order *n* = *n*_min_(*l*) by the block (*m, k*) = ((*n −* 1)*/*2, 0), whose only allocation is *p*_*q*_ = |*l*_*q*_|. For this block *D >* 0 (each 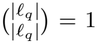 and each 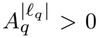) and *A*_(*n*−1)*/*2,0_ ≠ 0, so the leading term is non-zero and *B*_***l***_ ≠ 0 for generic parameters.
ii. At 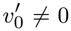, every *k* contributes, so blocks of both parities of *n* = 2*m* + 1 *− k* occur. For any *l*, the order parity required by Lemma 1 is therefore available from *n*_min_(*l*) upwards in steps of two, and the same leading-order argument gives *B*_***l***_ *≠* 0 generically. □

### A.8 Collapse along constant-order diagonals

#### Grouping by nonlinear order

For a fixed line *l*, the coefficient in Equation (A.12) is a double sum over Taylor blocks (*m, k*), each multiplied by a combinatorial factor that depends on the block only through the signal order *n* = 2*m* + 1 *− k*. Writing this factor as

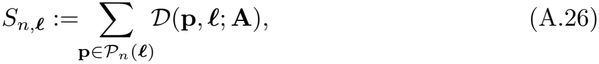

every block on the diagonal 2*m* + 1 *− k* = *n* shares the same *S*_*n*,***l***_. Summing each diagonal first rewrites Equation (A.12) as

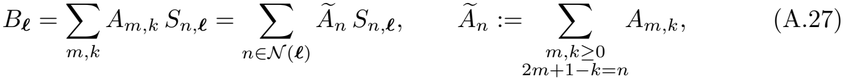

with *N* (*l*) the admissible orders of Lemma 1. The collapse separates the two dependences: the *collapsed coefficient Ã* _*n*_ carries the sigmoid parameters and the bias, whereas the *geometric factor S*_*n*,***l***_ carries the combinatorial dependence on the line and the carrier amplitudes.

#### Parametrising the diagonal

Along a diagonal, the two block indices are no longer independent: fixing *n* ties *k* to *m* through *k* = 2*m* + 1 *− n*, which leaves a single free index,

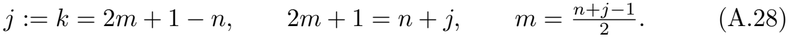

Because *j* increases by two when *m* increases by one, *j* runs over a single parity class, *j ≥ j*_0_ with *j*_0_ = 0 for odd *n* and *j*_0_ = 1 for even *n*. Substituting Equation (A.28) into *A*_*m,k*_ (Equation (A.13)), applying the Euler relation *B*_2*p*_ = (*−* 1)^*p*−1^ 2 (2*p*)! (2*π*)^−2*p*^ *ζ*(2*p*) (Abramowitz and Stegun 1964, Equation 23.2.16) with 2*p* = 2*m* + 2 = *n* + *j* + 1, and using (2*m* + 2)!*/*(2*m* + 2) = (2*m* + 1)! = (*n* + *j*)!, the diagonal term becomes

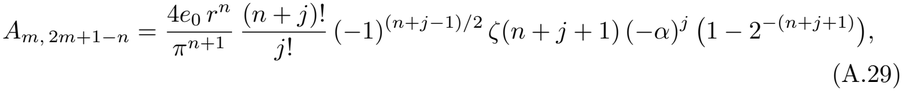

with the scaled bias 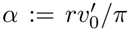. Two manipulations produce Equation (A.29): the numerator is split as (2^2*m*+2^ *−* 1)*/*(2*π*)^2*m*+2^ = *π*^−(*n*+*j*+1)^ *−* (2*π*)^−(*n*+*j*+1)^, which gives the factor (1 *−* 2^−(*n*+*j*+1)^), and the powers of *r*, 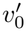 and *π* combine into (*−α*)^*j*^ *r*^*n*^*/π*^*n*+1^.

#### Closed form

Summing Equation (A.29) over the admissible *j* and inserting the Dirichlet series *ζ*(*s*) = ∑_*q*≥1_ *q*^−*s*^ yields the collapsed coefficient in closed form. The Dirichlet series converges only for *s >* 1; here *s* = *n* + *j* + 1 = 2*m* + 2 *≥* 2, because *n* + *j* = 2*m* + 1 is an odd integer *≥* 1, so the series converges for every term.

##### Lemma 2

(Collapsed coefficient) *For n ≥* 1 *and* |*α*| *<* 1,

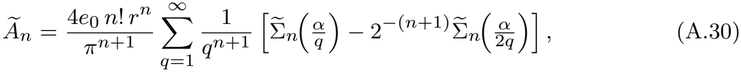

*where*

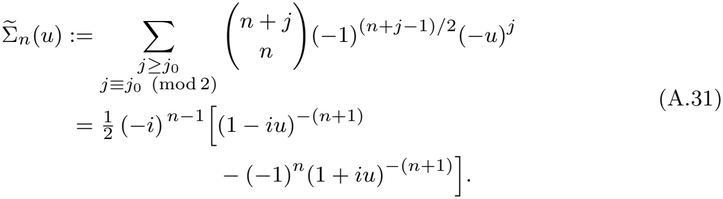

*Proof* Using 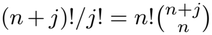 and 1 *−* 2^−(*n*+*j*+1)^ = 1 *−* 2^−(*n*+1)^2^−*j*^ in Equation (A.29), and inserting *ζ*(*n* + *j* + 1) =∑_*q*≥1_ *q*^−(*n*+*j*+1)^, the factor *q*^−*j*^ is absorbed into the argument, which gives Equation (A.30) with the sum over *j* of Equation (A.31). For the closed form of 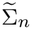, write *j* = *j*_0_ + 2*t*, so that the sum runs over *t ≥* 0. The parity restriction is enforced by projecting the binomial generating function 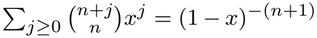 onto its even or odd part, 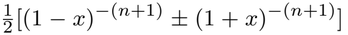, according to *j*_0_. Evaluating at *x* = *iu* and absorbing the sign (*−* 1)^(*n*+*j*−1)*/*2^ and the prefactor (*− i*)^*n*−1^ gives Equation (A.31). The binomial series converges for |*x*| = |*u*| *<* 1, and the largest argument in Equation (A.30), at *q* = 1, is 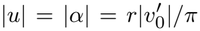 . This is smaller than one under the standing condition in Equation (A.10), because ∑ _*q*_ *A*_*q*_ *≥* 0 implies 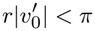; the series therefore converges. □

Together with Equation (A.26), Lemma 2 reduces the triple sum of Equation (A.12) to a single sum over orders,

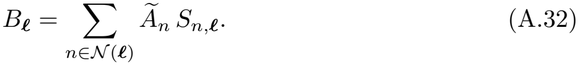

#### *Structure of* 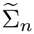

Writing 1 *± iu* = *ρ e*^±*iϑ*^ with 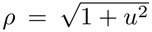 and *ϑ* = arctan *u*, the closed form in Equation (A.31) separates into an amplitude and a phase,

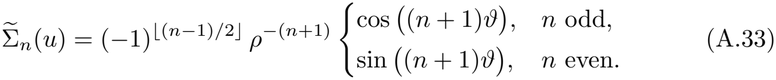

The function 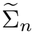 is thus a damped oscillation in the order: the amplitude *ρ*^−(*n*+1)^ = (1+*u*^2^)^−(*n*+1)*/*2^ decays geometrically at a rate set by the scaled bias *u* = *α/q*, while the phase (*n* + 1)*ϑ* carries the sign alternation that the bias imposes on successive orders, information that a treatment based only on magnitudes would lose. In particular, 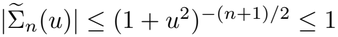.

#### Decay with nonlinear order

The contribution of each order is controlled by a competition between factorials. Using 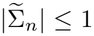 in Equation (A.30), the bracket is bounded by 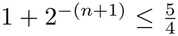, and ∑ _*q*_ *q*^−(*n*+1)^ = *ζ*(*n* + 1) *≤ ζ*(2) for *n ≥* 1, so that

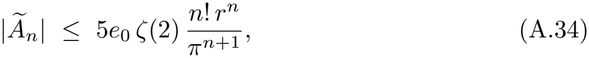

a bound that grows factorially with *n*. The geometric factor provides the opposing suppression.

##### Lemma 3

(Suppression of the geometric factor) *For every l and n ≥ n*_min_(*l*),

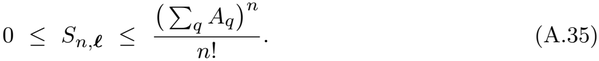

*Proof* Every binomial coefficient is at most the sum of its row, 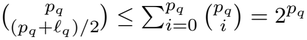, so that, by Equation (A.13), the factors of two cancel: 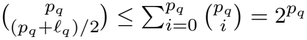 . Because every term of *D* is non-negative, the sum over admissible allocations is bounded by the sum over all **p** with |**p**| = *n*, which by the multinomial theorem equals 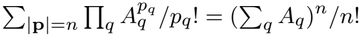.

Combining Equations (A.34) and (A.35), the contribution of order *n, β*_*n*_(*l*) := *Ã* _*n*_ *S*_*n*,***l***_, whose sum over *n* is *B*_***l***_, satisfies

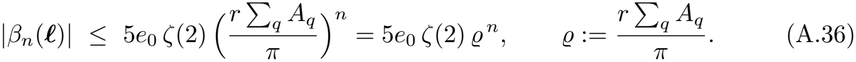

The two factorials cancel exactly, leaving a geometric decay in *n* at rate *ϱ*, which is smaller than one precisely because of the convergence condition in Equation (A.10). The series in Equation (A.32) is therefore dominated by its minimal order, with the higher orders *n*_min_ + 2, *n*_min_ + 4, … contributing geometrically less. Consequently, lines of low total multiplicity, which enter at low order, such as the pairwise difference tones, are typically much stronger than lines of high multiplicity, which enter only at high order.

### A.9 Numerical validation

Theorem 1 is an exact statement: the output of the sigmoid computed directly, sample by sample, must coincide with the sum of cosines in Equation (A.11) built from the coefficients of Section A.8, both in time and in frequency. We perform this test on an input that reproduces the situation of interest in the main text (Section 2): several fast carriers, close in frequency, whose superposition beats.

#### Setup

The sigmoid of Equation (A.1) takes the JR parameters *e*_0_ = 2.5 s^−1^, *r* = 0.56 mV^−1^ and *v*_0_ = 6 mV (Table B.1). The input of Equation (A.2) is a multitone of *Q* = 3 carriers at *f* = (10.00, 10.30, 10.72) Hz, with amplitudes *A* = (1.0, 0.8, 0.6) mV and phases *ϕ* = (0, 0.9, 2.1) rad, centred on the operating point *A*_0_ = 5 mV. The operating point therefore lies below threshold, with effective bias 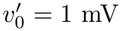 (Equation (A.3)). The carriers are detuned by 0.30, 0.42 and 0.72 Hz, so that the input shows a clear beat (Figure A.1A), yet its spectrum contains only the three carrier lines (Figure A.1B): the beat exists only as an amplitude modulation. The convergence condition of Equation (A.10) holds with margin, 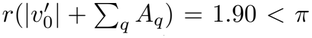, so that the whole excursion of *v*(*t*) lies inside the region where the series converges (Figure A.1C). The signals are sampled at 1 kHz for *T* = 50 s. All three carrier frequencies are integer multiples of the frequency resolution 1*/T* = 0.02 Hz, so that every lattice frequency *l·*ω falls exactly on a bin of the discrete Fourier transform.

#### Computation

The line amplitudes are obtained from the collapsed form in Equation (A.32), which factorises each amplitude into a part that depends only on the sigmoid and its operating point, the collapsed coefficients *Ã* _*n*_, evaluated with the closed form of Lemma 2, and a part that depends only on the input, the geometric factors *S*_*n*,***l***_ of Equation (A.26). Because each term of Equation (A.26) is a product of one factor per carrier, *S*_*n*,***l***_ is evaluated exactly as a discrete convolution over carriers, without enumerating the allocations **p**. Amplitudes are computed for every lattice index with total multiplicity *n*_min_(*l*) *≤ N* = 31, where *N* is the truncation order defined below (20,864 index vectors, one per pair *± l* by Proposition 1), and the output is synthesised as the sum of cosines of Equation (A.11).

#### Truncation order

The only approximation in the reconstruction is the truncation of the sum over orders in Equation (A.32). For a truncation order *N*, we keep the orders *n ≤ N* :

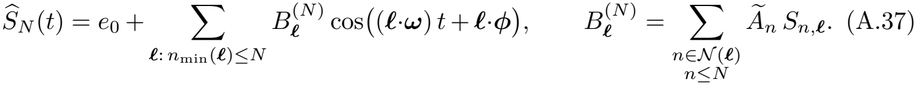

The order *n* is the signal order of Section A.6, so *N* is the highest order of intermodulation retained. It is *not* a truncation of the Taylor series about the threshold (Equation (A.9)). Truncating at order *N* has two effects on the spectrum: lines with *n*_min_(*l*) *> N* cannot be formed and are absent, and lines with *n*_min_(*l*) *≤ N* are present but lack their contributions from orders above *N* (Lemma 1).

#### Time domain

At *N* = 31, the reconstruction cannot be distinguished from the exact output at any scale (Figure A.1D and E). The largest pointwise deviation over the 50 s record is 2.3 *×* 10^−12^ s^−1^, and the root-mean-square error, relative to the standard deviation of the output, is 10^−13^.

#### Convergence with the truncation order

The maximum error of *Ŝ*_*N*_ decreases log-linearly with *N* (Figure A.1H). A log-linear fit gives a reduction factor of 0.42 per order, close to the rate *ϱ* = 0.43 of Equation (A.36). The origin of this decay is visible line by line in Figure A.1I, which shows the contributions |*β*_*n*_(*l*) | = |*Ã*_*n*_*S*_*n*,***l***_| of each order to four representative lines: a carrier (*f*_1_), a difference tone (*f*_1_ *− f*_2_), a second harmonic (2*f*_1_) and a third-order product (2*f*_1_ *− f*_2_). Three features of the theory appear directly. (i) Each line is first fed at its total multiplicity *n*_min_(*l*): order 1 for the carrier, order 2 for the difference tone and the harmonic, and order 3 for the third-order product. (ii) From there on, each line is fed only at every other order, *n* = *n*_min_ + 2*R*, as required by Lemma 1. Because the operating point is biased 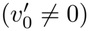, both parities of *n* occur, so that even-order lines such as the difference tone exist at all (Corollary 2(ii)); at the centred operating point 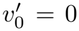, the difference family would vanish identically. (iii) All contributions decay geometrically, parallel to the upper bound of Equation (A.36): the factorial growth of *Ã*_*n*_ (Equation (A.34)) is exactly cancelled by the factorial suppression of *S*_*n*,***l***_ (Lemma 3). The truncation error at order *N* is the sum of all neglected contributions with *n > N* . Because these decay geometrically, the error is dominated by order *N* + 1 and inherits the rate *ϱ*, which produces the log-linear decay of Figure A.1H.

#### Frequency domain

The spectrum of the exact output (Figure A.1F) is organised in clusters centred on 0, 10, 20, … Hz, one for each value of |∑_*q*_ *ℓ*_*q*_|. The cluster with |∑_*q*_ *ℓ*_*q*_| = 1 surrounds the carriers, those with |∑_*q*_ *ℓ*_*q*_| ≥ 2 surround their harmonics, and the cluster at baseband is the difference family, ∑_*q*_ *ℓ*_*q*_ = 0. The baseband cluster, magnified in Figure A.1G, is the demodulated beat: it is absent from the input spectrum (Figure A.1B) and is created by the even orders of the nonlinearity. Its strongest lines are the pairwise difference tones *f*_2_ − *f*_1_ (0.30 Hz), *f*_3_ − *f*_1_ (0.72 Hz) and *f*_3_ − *f*_2_ (0.42 Hz), which enter at the lowest order (*n*_min_ = 2); combinations of higher multiplicity, such as ***ℓ*** = (−2, 1, 1) (*n*_min_ = 4), are progressively weaker. Within each cluster, lines are spaced by integer combinations of the detunings, and their amplitudes decrease with total multiplicity, as predicted by Equation (A.36). The predicted one-sided amplitudes match every exact line: over the 1,746 lines with amplitude above 10^−12^ s^−1^, the largest complex discrepancy is 1.3 × 10^−13^ s^−1^. Outside the truncated lattice of order *n*_min_(***ℓ***) ≤ 31, no exact Fourier coefficient exceeds 4.6 × 10^−14^ s^−1^, the floating-point floor, in agreement with Corollary 1.

Together, the time-domain and spectral comparisons confirm Theorem 1 and its collapsed form to floating-point accuracy, with a truncation error that behaves as predicted in Section A.8.

### A.10 Difference tones from an odd nonlinearity: the role of the operating point

Section A.7 shows that the difference family is fed only by even signal orders, and that these orders survive only when the operating point is displaced from the centre of the sigmoid (Corollary 2). The parity that matters is therefore not that of the nonlinearity as a whole, but that of the nonlinearity *about the operating point*. This section illustrates the point with the simplest system whose nonlinearity is purely odd: the normal form of the pitchfork bifurcation. Depending on a single parameter, the system oscillates either about a symmetric fixed point, where it cannot generate difference tones, or about an asymmetric one, where it does.

We consider the first-order system

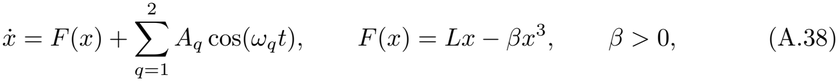

driven by two carriers of angular frequencies *ω*_*q*_ = 2*πf*_*q*_. The field *F* is an odd function of *x*: it contains only a linear and a cubic term.

#### Fixed points

Without forcing, the fixed points solve *F* (*x*^*^) = *x*^*^(*L − βx*^*2^) = 0, which gives

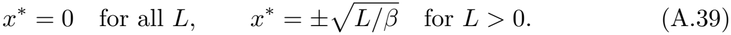

**Fig. A.1.**
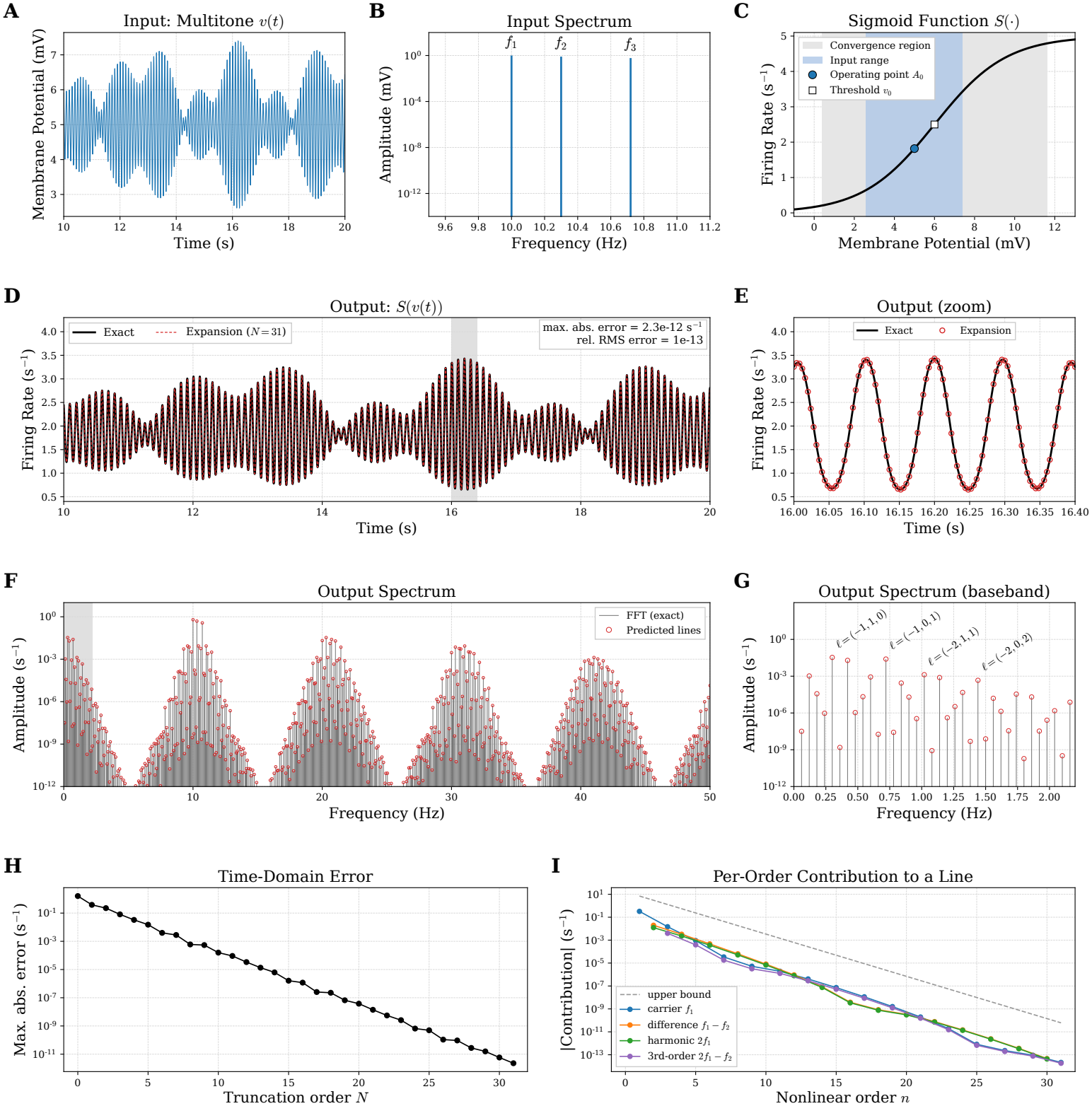
Numerical validation of the spectral expansion of the sigmoid. (A) Input multitone of three close carriers (10.00, 10.30 and 10.72 Hz); the superposition beats. (B) Input spectrum: all energy lies at the carriers, and the beat has no line of its own. (C) Sigmoid with the operating point *A*_0_, the threshold *v*_0_, the input range (blue) and the convergence region (grey). (D) Exact output (black) and expansion truncated at *N* = 31 (red, dashed), with the maximum and relative root-mean-square errors; the grey band marks the window of panel E. (E) Magnified view of the largest envelope excursion. (F) Output spectrum up to 50 Hz: exact fast Fourier transform (grey) and predicted lines (red); every line lies on the intermodulation lattice, and the grey band marks the range of panel G. (G) Baseband cluster, the difference family that encodes the beat, with the strongest lines labelled by their index *l*. (H) Maximum error as a function of the truncation order *N*, decaying log-linearly. (I) Contribution of each order to four representative lines, decaying geometrically below the bound of Equation (A.36) (dashed); this decay sets the slope in panel H.

Their stability follows from the slope of the field, *F* ^′^(*x*^*^) = *L −* 3*βx*^*2^. At the origin, *F* ^′^(0) = *L*, so *x*^*^ = 0 is stable for *L <* 0 and unstable for *L >* 0. On the outer branches, 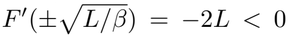, so both are stable whenever they exist. At *L* = 0, the origin loses stability and the two symmetric branches appear: a supercritical pitchfork bifurcation (Figure A.2A). In each regime, we denote by *γ* := *−F* ^′^(*x*^*^) the relaxation rate of the stable fixed point, that is, *γ* = *−L* for *L <* 0 and *γ* = 2*L* for *L >* 0.

#### Two operating regimes

For weak forcing, the trajectory remains close to a stable fixed point and oscillates about it, so the fixed point plays the role that the operating point *A*_0_ plays for the sigmoid (Section A.1). The two regimes differ in where this operating point lies on the field (Figure A.2B and C).

- *Regime (i), L <* 0. The operating point is the origin, the centre of symmetry of *F* . Excursions +*y* and *− y* meet restoring forces of equal magnitude and opposite sign, so the nonlinearity bends the peaks and troughs of the oscillation by the same amount.
- *Regime (ii), L >* 0. The operating point 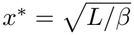 lies on one flank of the cubic, away from its centre of symmetry. Around it, the field curves differently on the two sides, so peaks and troughs are bent by different amounts.

Intuitively, a symmetric distortion leaves the mean of the oscillation unchanged, whatever the envelope does. An asymmetric distortion stretches one side of the oscillation more than the other, so that the mean shifts by an amount that grows with the oscillation amplitude. When the two carriers beat, the amplitude follows the beat, and so does the mean: the slow beat appears as a genuine slow component of *x*(*t*), that is, as difference tones. The perturbation analysis below makes this precise.

##### A.10.1 Dynamics of a small perturbation

Write *x*(*t*) = *x*^*^ + *y*(*t*), with *x*^*^ the stable fixed point of the regime. Because *F* is a cubic polynomial, its expansion about *x*^*^ is exact,

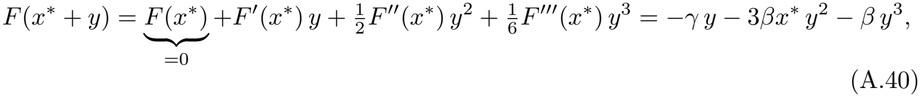

so that the perturbation obeys

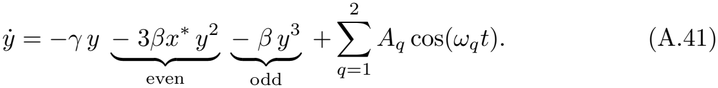

About the operating point, the odd cubic field acquires an even, quadratic term whose coefficient, *−* 3*βx*^*^, is proportional to the displacement of the operating point from the centre of symmetry. This is the exact analogue of the sigmoid, in which the even orders are weighted by powers of the bias 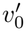 (Section A.7). In regime (i), *x*^*^ = 0 and Equation (A.41) is invariant under the simultaneous change (*y, A*_*q*_) *↦* (*−y, −A*_*q*_), so that the steady-state response contains only odd orders in the forcing and only lines with *l*_1_ + *l*_2_ odd: the difference tone *l* = (1, *−*1) is absent to all orders. For commensurate carriers, a line with *l*_1_ + *l*_2_ odd can fall at the same frequency: with the carriers at 1.0 and 1.1 Hz used below (ratio 10:11), *l* = (10, *−* 9) also lies at 0.1 Hz, but it enters at order 19 and is far below the numerical floor. In regime (ii), solving Equation (A.41) perturbatively in the forcing amplitude gives, at first order, *y*^(1)^(*t*) = ∑_*q*_ *a*_*q*_ cos(*ω*_*q*_*t − θ*_*q*_) with 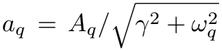 and *θ*_*q*_ = arctan(*ω*_*q*_*/γ*). At second order, the quadratic term acts on the square of this response, whose slow part is the squared envelope, and generates a difference tone of amplitude

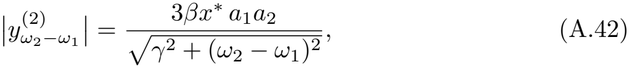

which is proportional to *x*^*^ and vanishes with it.

##### A.10.2 Numerical test

###### Setup

We integrate Equation (A.38) with *β* = 1, carriers at *f* = (1.0, 1.1) Hz, so that the difference tone lies at 0.1 Hz, and amplitudes *A*_1_ = *A*_2_ = 0.2, using an eighth-order Runge–Kutta scheme with relative and absolute tolerances of 10^−10^ and 10^−12^. Each run starts at its stable fixed point, *x*^*^ = 0 for *L <* 0 and 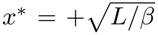 for *L >* 0. A transient of max(200 s, 20*/γ*) is discarded, and the analysis window spans 1000 s, an integer number of periods of the common 10 s period of the carriers, so that line amplitudes are extracted without spectral leakage. A difference tone is considered present if its amplitude exceeds ten times a numerical floor.

###### Results

The two regimes behave as predicted (Figure A.2D–G). In regime (i) (*L* = *−* 0.5), the oscillation beats, but its slow component is flat (Figure A.2D). The spectrum contains only lines with *l*_1_ + *l*_2_ odd, namely the carriers and odd combinations such as 2*f*_1_ *− f*_2_, 2*f*_2_ *− f*_1_ and 3*f*_1_ *−* 2*f*_2_, at 0.7–1.3 Hz and around 3 Hz, and the 0.1 Hz line remains at the numerical floor (Figure A.2F). The oscillation is also symmetric about the operating point, with extremes at *−* 0.060 and +0.060. In regime (ii) (*L* = 0.3), the same beat produces a slow undulation of the mean at 0.1 Hz (Figure A.2E), and the spectrum also contains the even combinations: the difference tone and its multiples at 0.1–0.4 Hz, and the second-harmonic cluster around 2 Hz (Figure A.2G). The oscillation is asymmetric about *x*^*^ = 0.548: its troughs reach 0.064 below the operating point, whereas its peaks reach only 0.056 above it.

Across a sweep of 40 values of *L ∈* [*−*1, *−*0.05] *∪* [0.05, 1] (Figure A.2H), the 0.1 Hz amplitude remains at the numerical floor (at most four times the floor of 1.3 *×* 10^−14^) for every *L <* 0, and lies between 9.4 *×* 10^−4^ and 1.7 *×* 10^−3^, more than ten orders of magnitude above the floor, for every *L >* 0. The transition therefore occurs between the two sampled values closest to the bifurcation, *L* = *−*0.05 and *L* = 0.05, that is, at the pitchfork. For *L >* 0, the measured amplitudes agree with the second-order prediction of Equation (A.42) to within 3%.

Figure A.2I summarises the mechanism. It shows the nonlinear part of the field about the operating point, *F* (*x*^*^ + *y*) *− F* ^′^(*x*^*^) *y*, over the range of the oscillation. In regime (i), it is odd (*− βy*^3^) and bends both sides of the oscillation equally. In regime (ii), it is dominated by the even term *−* 3*βx*^*^*y*^2^, which bends both sides in the same direction and therefore distorts peaks and troughs unequally.

###### Implication

An odd nonlinearity does not by itself exclude difference tones. What excludes them is an operating point at the centre of symmetry of the nonlinearity, where every even order vanishes identically. Any mechanism that displaces the operating point, such as a bifurcation, a constant input or a bias, turns on the even orders, with a strength proportional to the displacement. The same selection rule therefore governs the cubic field and the sigmoid (Section A.7): what matters is the parity of the nonlinearity about the operating point, not the parity of its global form.

**Fig. A.2.**
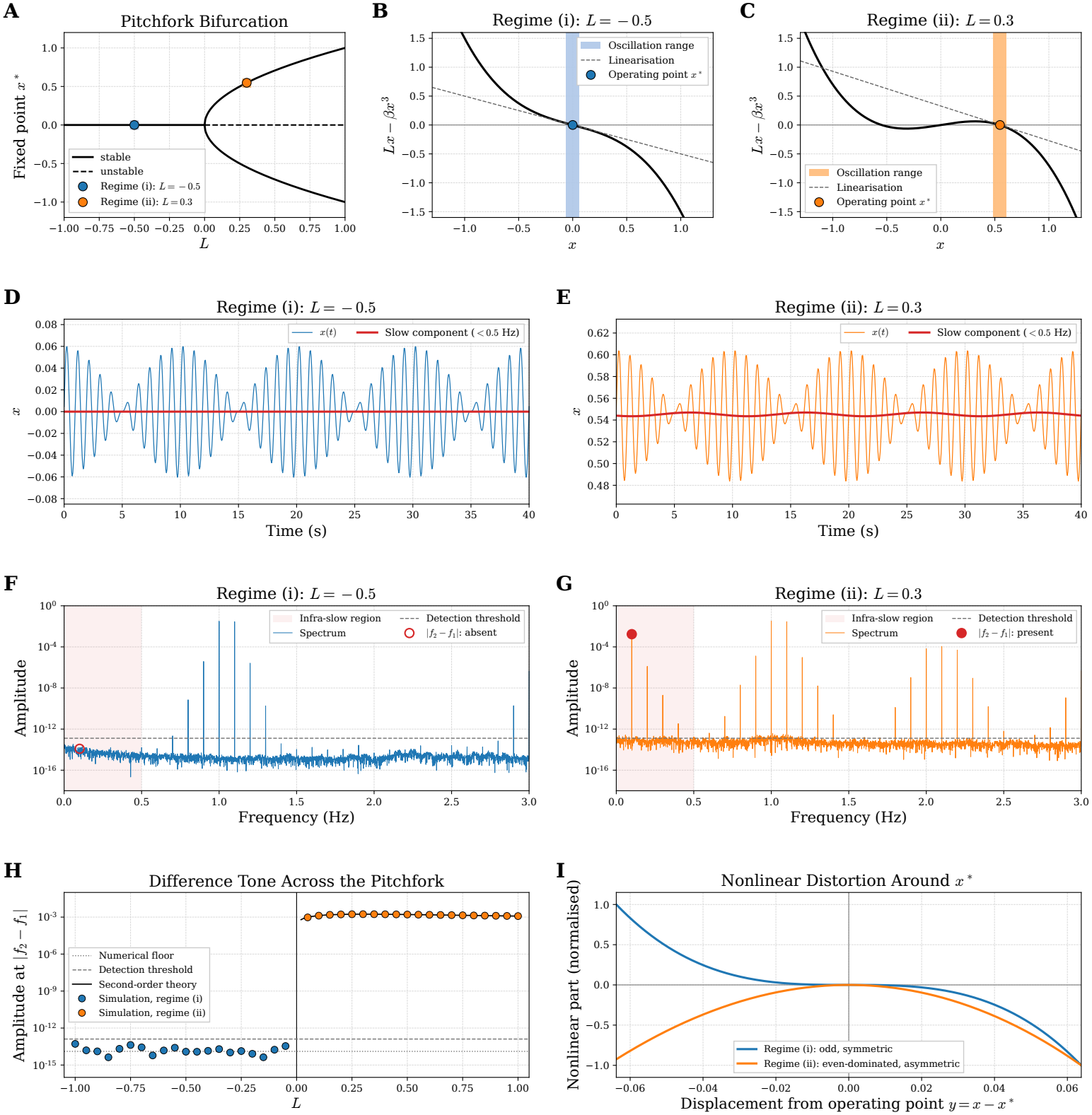
Difference tones in a cubic system depend on the symmetry of the operating point. (A) Pitchfork bifurcation of 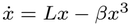: stable (solid) and unstable (dashed) fixed points. The two operating points studied are marked, with the range of the forced oscillation shaded. (B, C) Field *Lx − βx*^3^ with the operating point, its linearisation (dashed) and the range of the oscillation (shaded). In regime (i), the operating point is the centre of symmetry of the field; in regime (ii), it lies on one flank. (D, E) Response to two carriers at 1.0 and 1.1 Hz, with the slow component below 0.5 Hz (red): flat in regime (i), undulating at the 0.1 Hz beat in regime (ii). (F, G) Amplitude spectra, with the infra-slow region shaded and the detection threshold (dashed). The difference tone at 0.1 Hz (red circle) is absent in regime (i), where only odd combinations appear, and present in regime (ii). (H) Amplitude at 0.1 Hz across the pitchfork, with the numerical floor (dotted), the detection threshold (dashed) and the second-order prediction of Equation (A.42) (solid). (I) Nonlinear part of the field about the operating point (normalised): odd and symmetric in regime (i); dominated by the even term in regime (ii), which distorts peaks and troughs unequally.

## Appendix B Jansen–Rit model

### B.1 Dependence on the external input

The intrinsic frequency of an isolated JR column is set by its constant external input *p*. As *p* increases, the column crosses a supercritical Hopf bifurcation into a limit-cycle regime (Grimbert and Faugeras 2006), within which the fundamental frequency *f*_JR_ of the autonomous oscillation depends monotonically on *p*. Figure B.1 quantifies this dependence over *p ∈* [200, 300] s^−1^, where *f*_JR_ increases smoothly from approximately 10.86 to 11.14 Hz. Because the mapping *p ↦ f*_JR_ is monotonic and single-valued, the input directly controls the intrinsic carrier frequency: a distribution of inputs across nodes produces a corresponding distribution of carrier frequencies, which is the frequency heterogeneity that the intermodulation mechanism requires. This relation is exploited throughout the coupled analyses, in which the intrinsic frequency of each node is tuned through its constant input.

**Fig. B.1.**
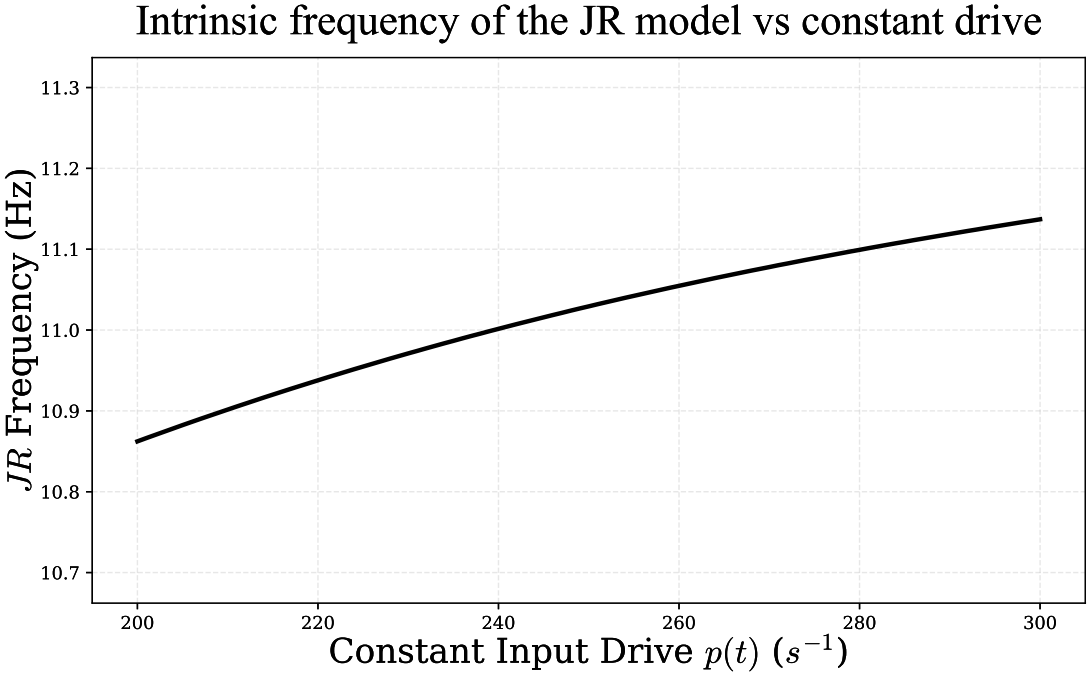
Dependence of the Jansen–Rit limit-cycle frequency on the constant external input. Fundamental frequency *f*_JR_ of the autonomous limit cycle as a function of the constant input *p*. Over *p ∈* [200, 300] s^*−*1^, *f*_JR_ increases monotonically from approximately 10.86 to 11.14 Hz, so that the input directly tunes the oscillation frequency of each column.

### B.2 Parameters

Table B.1 lists the standard parameter values of the JR model used throughout this work (Jansen and Rit 1995; Grimbert and Faugeras 2006).

**Table B.1.** Standard parameters of the Jansen–Rit neural mass model (Jansen and Rit 1995; Grimbert and Faugeras 2006)

| Parameter | Description | Value |
|---|---|---|
| *A* | Maximal amplitude of the excitatory postsynaptic potential | 3.25 mV |
| *a* | Excitatory synaptic rate constant | 100 s<sup>−1</sup> |
| *B* | Maximal amplitude of the inhibitory postsynaptic potential | 22 mV |
| *b* | Inhibitory synaptic rate constant | 50 s<sup>−1</sup> |
| *C*<sub>1</sub>, *C*<sub>2</sub>, *C*<sub>3</sub>, *C*<sub>4</sub> | Intrinsic connectivity constants | 135, 108, 33.75, 33.75 |
| *e*<sub>0</sub> | Half of the maximal firing rate | 2.5 s<sup>−1</sup> |
| *v*<sub>0</sub> | Firing threshold (potential at half-maximal firing rate) | 6 mV |
| *r* | Steepness of the sigmoid (slope at inflection *e*<sub>0</sub>*r*/2 = 0.70 s<sup>−1</sup>mV<sup>−1</sup>) | 0.56 mV<sup>−1</sup> |

## Appendix C Whole-Brain Model

The whole-brain simulations of Section 4.3 were built on the default structural connectome of The Virtual Brain (Sanz Leon et al. 2013), shown in Figure C.1.

**Fig. C.1.**
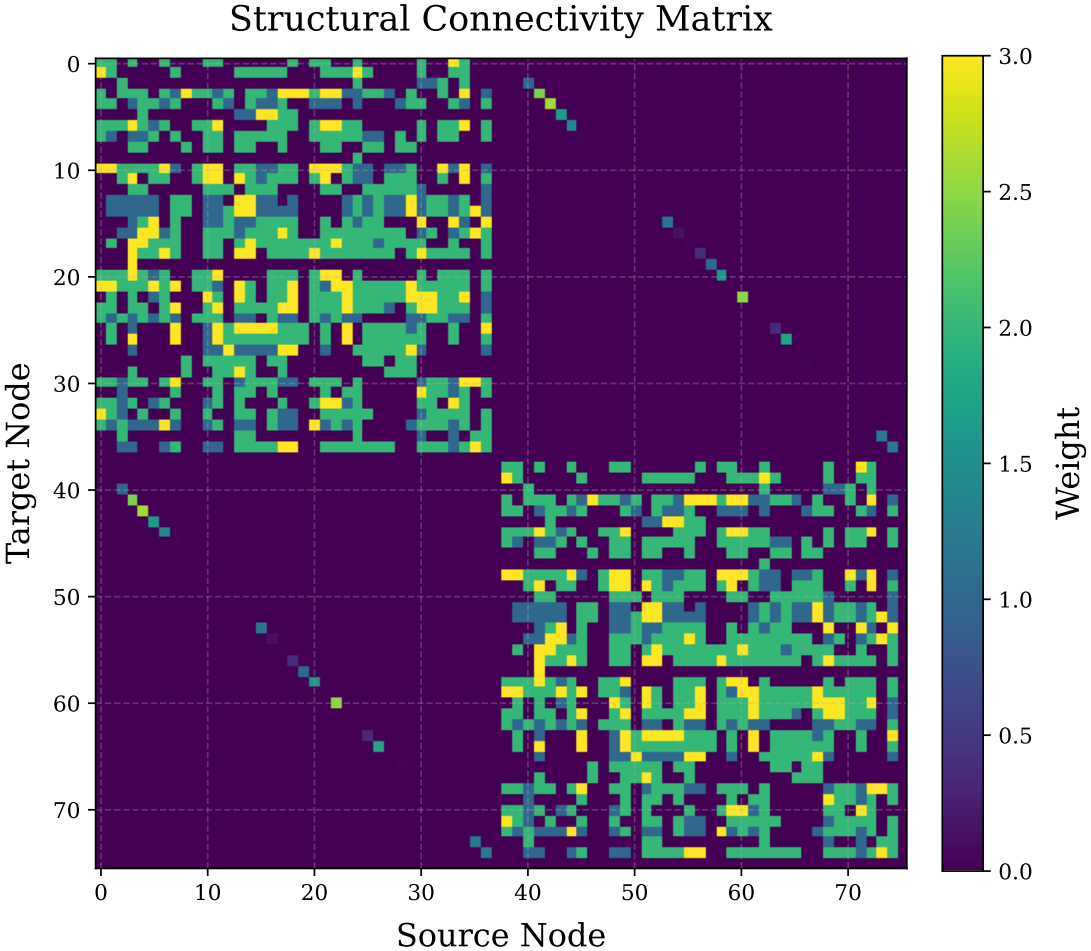
Structural connectivity of the whole-brain model. Connection weights of the default 76-region connectome of The Virtual Brain, defined on the Regional Map parcellation (38 regions per hemisphere) and derived from macaque tract-tracing data (CoCoMac) mapped onto the human cortex. Before entering the model, self-connections are removed, the two regions without connections (left and right corpus callosum) are excluded, and the resulting 74-node matrix is row-sum normalised. The normalised matrix is scaled by the global coupling *G* in all simulations.

## Appendix D Balloon–Windkessel haemodynamic model

The Balloon–Windkessel model transduces local neural activity into a BOLD signal through a sequence of haemodynamic state variables. We use the formulation of Friston et al. (2000), with the parameter values listed in Table D.1.

Neural activity drives an abstract vasodilatory signal *s*^′^, which increases the cerebral blood inflow *f* . The venous compartment is modelled as an elastic balloon that inflates with inflow and deflates passively according to its biomechanical compliance, so that its blood volume *v* lags behind *f* . The deoxyhaemoglobin content *q* reflects the balance between delivery by inflow and clearance by outflow, with the oxygen extraction fraction taken as a function of inflow alone (Buxton and Frank 1997). All four variables are expressed relative to their resting values.

These processes give four coupled nonlinear ordinary differential equations,

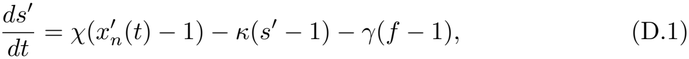

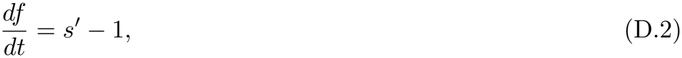

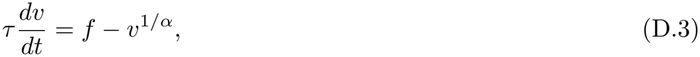

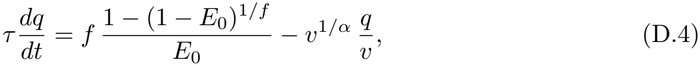

where 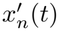 is the relative neural drive of Equation (10) and *χ* = 1 s^−2^ is an implicit unit gain to ensure dimensional consistency. In Equation (D.1), the vasodilatory signal is produced by the neural drive and damped by two feedback terms: its own decay, at rate *κ*, and autoregulation by blood flow, at rate *γ* (Friston et al. 2000). Equation (D.2) integrates this signal into inflow. Equation (D.3) describes the balloon: the volume changes with the difference between inflow and the passive outflow *v*^1*/α*^, over the transit time *τ*, and the outflow follows Grubb’s law with stiffness exponent *α* (Grubb et al. 1974). Equation (D.4) balances the deoxyhaemoglobin delivered by inflow, through the extraction fraction [1 *−* (1 *− E*_0_)^1*/f*^]*/E*_0_, against that cleared by outflow.

The relative BOLD signal change follows from *q* and *v* (Buxton et al. 1998; Obata et al. 2004),

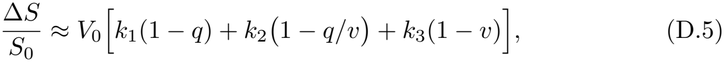

where *V*_0_ is the resting venous blood volume fraction and the coefficients *k*_1_, *k*_2_ and *k*_3_ depend on the acquisition parameters (Obata et al. 2004),

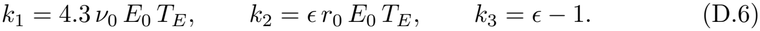

**Table D.1.**
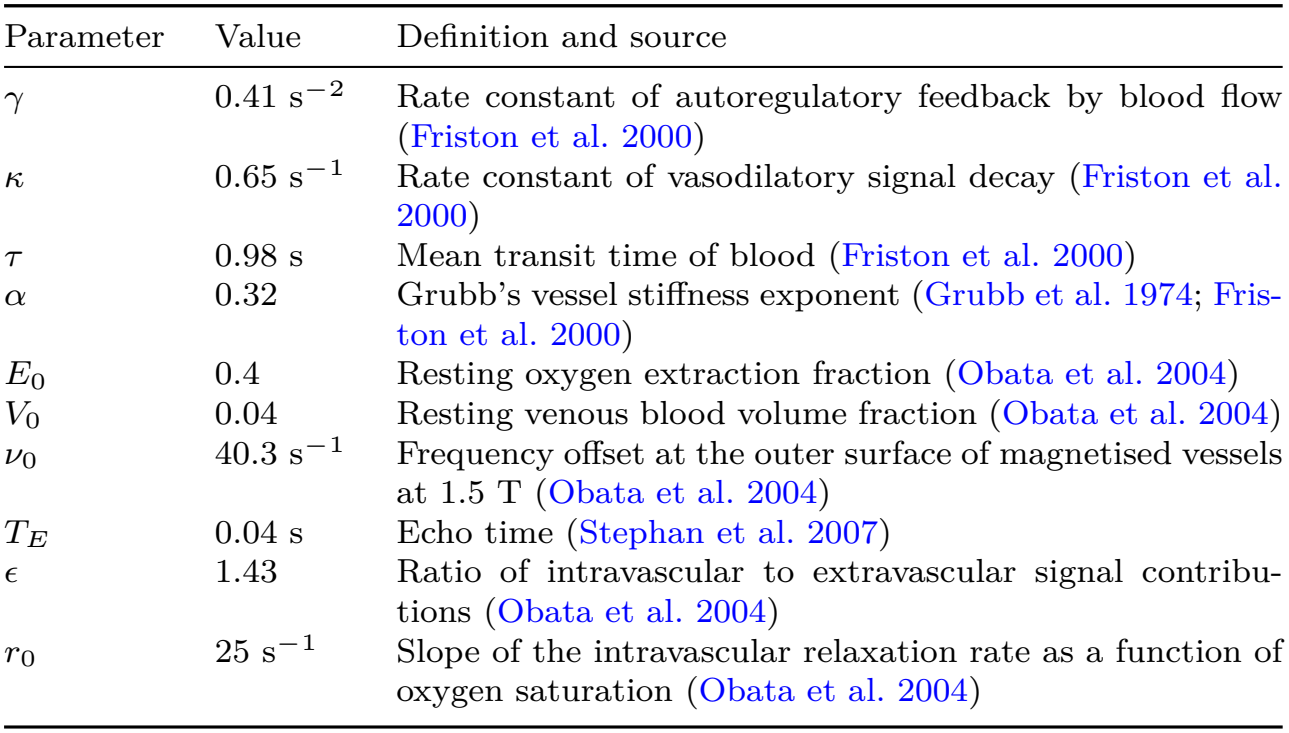
Parameters of the Balloon–Windkessel model.

## Appendix E Simulation and analysis settings

All neural simulations use the Jansen–Rit model integrated with a fourth-order Runge–Kutta scheme. The sampling frequency *f*_*s*_ = 256 Hz is *both* the integration rate (fixed step Δ*t* = 1*/f*_*s*_ *≈* 3.9 ms) and the rate at which the state is stored; no decimation is applied, so the integration and saved sampling rates coincide. Every run starts from zero initial conditions, and the transient listed in Table E.1 is discarded before analysis. External inputs are deterministic (constant or sinusoidal, with zero input noise); in the whole-brain model the per-node baseline inputs are drawn once from the uniform distribution 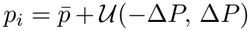 with the seed of Table E.1, and the structural connectivity is row-sum normalised. Inputs are given in the firing-rate units of the model (s^−1^); 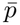 is the mean input and Δ*P* the input spread, defined as a half-width. Table E.1 lists, for each figure, the network, the analysed length and discarded transient, the parameter grid or sweep, the inputs and coupling, and the random seed (only the whole-brain runs use one; all other runs are deterministic).

### Spectral and power estimates

Power spectral densities are estimated with Welch’s method and a Hann window. For the two-column maps, sweeps and example traces, the step-size check and Figure B.1, the entire post-transient record is taken as a single segment, so the frequency resolution equals 1*/T*_an_. The spectra of Figure 2 use segments of 150 s (resolution 0.0067 Hz), and in Figure 3 the broadband panels use segments of 100 s (resolution 0.01 Hz), the Arnold-tongue panel the entire 2000 s record as a single segment and the infra-slow panel segments of 2000 s of the 4000 s record (both with resolution 0.0005 Hz). The derived quantities are: the infra-slow (low-frequency) power, obtained by summing the PSD over the ISB, taken from 0.0005 to 0.1 Hz (for records analysed at a resolution of 0.0005 Hz or coarser, this lower limit only excludes the zero-frequency bin; for finer resolutions, such as the single-segment 10000 s traces, it also excludes the few bins below 0.0005 Hz); the alpha-band spectral entropy, computed over 6–14 Hz (Section 3.2); and the phase synchronisation, obtained after a 6–14 Hz zero-phase fourth-order Butterworth band-pass followed by the Hilbert transform. In the whole-brain model, the PSD of each node used for the spectral entropy is computed from a single Welch segment spanning the full 600 s analysed record (resolution 1*/*600 Hz); it is then smoothed with a Gaussian kernel of standard deviation 0.003 Hz and rebinned into bins of 0.006 Hz, and the entropy is evaluated over the *K* bins of the 6–14 Hz band. The BOLD power is the total temporal variance of the BOLD signal (Section 3.2); the Balloon–Windkessel low-pass (cutoff *∼* 0.1 Hz) confines this variance to low frequencies, so no explicit frequency band is applied to it.

#### E.1 Integration step-size check

The slow dynamics of interest emerge at small detunings, where the difference frequency between carriers is of the order of 0.01 Hz, so it is important to confirm that they are a property of the model rather than of the fixed integration step Δ*t* = 1*/f*_*s*_. We repeated the two-column bidirectional simulation 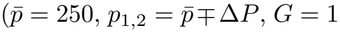, 520 s, first 20 s discarded) at three integration rates, *f*_*s*_ *∈ {*256, 512, 1024*}* Hz, and across input spreads Δ*P* spanning the locked, transition and desynchronised regimes. Table E.2 reports the phase-locking value, the infra-slow power of the mean firing rate (below 0.1 Hz) and the mean BOLD power. In the locked regime (Δ*P* = 4, PLV = 1), the infra-slow and BOLD powers lie at the numerical floor, so their variation across rates carries no information. Next to the locking boundary (Δ*P* = 7), refining the step from 256 to 512 Hz lowers the PLV from 0.884 to 0.861, raises the infra-slow power by 3% and raises the BOLD power from 1.05 *×* 10^−8^ to 1.20 *×* 10^−8^; the 512 and 1024 Hz results agree to within 1%. At 256 Hz the BOLD power next to the locking boundary is therefore 12.5% below the converged value, and the unlocking threshold may be displaced slightly; this matters for the position of the BOLD peak, which lies just after unlocking (Figure 5B). For Δ*P ≥* 10, all three observables agree to within 1% across rates. The whole-brain model, in which pairwise detunings can be smaller than in the two-column case, was not included in this check.

**Table E.1.** Per-figure simulation settings. *T*_an_ is the analysed length and *T*_tr_ the discarded transient (s). Grids are given as (range) *×* (range) with the number of points; sweeps list the swept parameter. “Maps” are the two-dimensional (*G*, Δ*P*) scans; “traces” are the single example time series; “examples” are the representative operating points whose spectra are shown. Inputs are in firing-rate units (s^*−*1^); 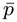 is the mean input, Δ*P* the input spread (half-width), *A*_ext_ the forcing amplitude and *G* the coupling.

| Figure | Network | *T*<sub>an</sub>/*T*<sub>tr</sub> (s) | Grid / sweep | Inputs & coupling | Seed |
|---|---|---|---|---|---|
| Fig. 2 | 1 column, forced | 7000/50 | three forcing conditions | *p̄* = 200; *A*<sub>ext</sub> = 1, *f*<sub>ext</sub> ∈ {off, 10.00, 10.65} Hz | — |
| Fig. 3 | 1 column, forced | 1000 (broad-band), 2000 (tongue), 4000 (ISB, BOLD)/20 | *f*<sub>ext</sub> ∈ [0.1, 40] Hz, 2001 pts (weak and strong); *f*<sub>ext</sub> ∈ [10, 11.8] Hz, 2001 pts (weak) | *p̄* = 200; *A*<sub>ext</sub> = 1 (weak), 190 (strong) | — |
| Fig. 4 | 2 columns, uni-directional | maps 500/20; traces 10000/20 | maps *G* ∈ [0, 3] × Δ*P* ∈ [0, 50], 60 × 60 | *p̄* = 250, *p*<sub>1,2</sub> = *p̄* ∓ Δ*P*; *G* = 1 (traces) | — |
| Fig. 5 | 2 columns, bidirectional | maps 500/20; sweeps 2000/20; traces 10000/20 | maps *G* ∈ [0, 3] × Δ*P* ∈ [0, 50], 60 × 60; sweeps (200 pts): Δ*P* ∈ [0, 50] at *G* = 1; *G* ∈ [0, 3] at Δ*P* = 13 | *p̄* = 250, *p*<sub>1,2</sub> = *p̄* ∓ Δ*P*; *G* = 1 (traces) | — |
| Fig. 6 | WBM, 74 nodes | 600/900 | maps *G* ∈ [0.05, 40] × Δ*P* ∈ [0.5, 60], 60 × 60; examples I–IV at (*G*, Δ*P*) = (30, 10), (20, 40), (40, 50), (5, 30) | *p̄* = 250; *p*<sub>*i*</sub> = *p̄* + 𝒰(−Δ*P*, Δ*P*) | 42 |
| Fig. B.1 | 1 column | 10000/20 per point | constant input *p* ∈ [200, 300] s<sup>−1</sup> in steps of 1 | *A*<sub>ext</sub> = 0 | — |
| Fig. C.1 | WBM, struc-tural | — | raw TVB weights (connectivity_76), row-sum nor-malised | — | — |

**Table E.2.** Integration step-size check for two bidirectionally coupled columns at input spread Δ*P* (*p*_1,2_ = 250 *∓* Δ*P* s^*−*1^), integrated at three rates *f*_*s*_. PLV: phase-locking value; ISB power: infra-slow power of the mean firing rate (0.0005–0.1 Hz); BOLD: mean of the two columns’ BOLD variances. Each block fixes Δ*P* and varies *f*_*s*_. At Δ*P* = 4 (locked, PLV = 1) the ISB and BOLD powers are at the numerical floor.

| Δ*P* | *f<sub>s</sub>* (Hz) | PLV | ISB power | BOLD power |
|---|---|---|---|---|
| 4 | 256 | 1.000 | 1.1 × 10<sup>−9</sup> | 6.2 × 10<sup>−17</sup> |
| 4 | 512 | 1.000 | 3.5 × 10<sup>−12</sup> | 6.8 × 10<sup>−17</sup> |
| 4 | 1024 | 1.000 | 3.9 × 10<sup>−11</sup> | 8.7 × 10<sup>−17</sup> |
| 7 | 256 | 0.884 | 7.5 × 10<sup>−4</sup> | 1.05 × 10<sup>−8</sup> |
| 7 | 512 | 0.861 | 7.7 × 10<sup>−4</sup> | 1.20 × 10<sup>−8</sup> |
| 7 | 1024 | 0.861 | 7.7 × 10<sup>−4</sup> | 1.20 × 10<sup>−8</sup> |
| 10 | 256 | 0.589 | 1.89 × 10<sup>−3</sup> | 2.93 × 10<sup>−8</sup> |
| 10 | 512 | 0.589 | 1.89 × 10<sup>−3</sup> | 2.94 × 10<sup>−8</sup> |
| 10 | 1024 | 0.589 | 1.89 × 10<sup>−3</sup> | 2.94 × 10<sup>−8</sup> |
| 13 | 256 | 0.498 | 1.85 × 10<sup>−3</sup> | 3.02 × 10<sup>−8</sup> |
| 13 | 512 | 0.497 | 1.85 × 10<sup>−3</sup> | 3.03 × 10<sup>−8</sup> |
| 13 | 1024 | 0.497 | 1.85 × 10<sup>−3</sup> | 3.03 × 10<sup>−8</sup> |
| 16 | 256 | 0.446 | 1.97 × 10<sup>−3</sup> | 2.67 × 10<sup>−8</sup> |
| 16 | 512 | 0.446 | 1.97 × 10<sup>−3</sup> | 2.67 × 10<sup>−8</sup> |
| 16 | 1024 | 0.446 | 1.97 × 10<sup>−3</sup> | 2.67 × 10<sup>−8</sup> |

## Footnotes

1 Empirical studies usually report ISOs over 0.01–0.1 Hz, because content below 0.01 Hz is removed as scanner drift; none of our conclusions depend on that lower edge.

2 Following radio-frequency terminology, we use the term *carriers* for the fundamental fast tones present in the JR model: the perturbed limit-cycle oscillation of the column and the external forcing or, in networks, the outputs of other columns.

